# Spiny mice are resistant to retinal fibrosis and display a capacity for ganglion cell recovery after NMDA-induced injury

**DOI:** 10.64898/2026.11.25.769164

**Authors:** Jessica D. Bills, Dara Buendia Castillo, Kaan Ihsan Eskut, Thanh Hoang, Clayton P. Santiago, Seth Blackshaw, Ashley W. Seifert, Ann C. Morris

## Abstract

Degenerative eye diseases affect millions of people and can ultimately lead to blindness. Facilitating regeneration of retinal neurons in mammals could prevent or slow vision loss. Spiny mice (genus *Acomys*) display remarkable regenerative abilities across many tissues, including the spinal cord. Utilizing the neurotoxin NMDA to damage inner retinal neurons, we assessed the response to retinal damage in *Acomys* using the well documented response of *Mus musculus* as a baseline for comparison. In response to acute retinal damage, two waves of cell proliferation were detected in *Acomys*: the first wave (1-4 dpi) mostly consisted of proliferating microglia, whereas the second wave (6-21 dpi) included microglia and Müller glia. Reactive gliosis was significantly reduced in *Acomys* compared to *Mus*, with minimal expression of acute gliotic markers such as GFAP and NES after injury. In *Acomys* retinas, proliferating microglia of various activation states were observed weeks after injury, whereas in *Mus,* the microglia returned to a resting state by 10 dpi. Additionally, by 121 dpi, recovery of RBPMS+ ganglion cells was detected in *Acomys*, a small number of which were also positive for EdU, suggesting they were derived from proliferating cells. Taken together, our results show that the retinal damage response in *Acomys* features an initial burst of microglial proliferation, followed by some Müller glial proliferation, reduced reactive gliosis, and RGC recovery. As such, these findings create a novel opportunity to explore potential mechanisms of retinal repair and neural recovery in mammals.

## Introduction

The retina is a small yet indispensable neural tissue that is essential for vision. Retinal degenerative diseases and injury lead to neuronal loss in humans, resulting in permanent vision impairment (Abdelsalam, Del Priore et al. 1999, Cabral, Lima de Carvalho et al. 2020). While progress has been made to treat these conditions, the field has yet to establish robust methods to successfully and stably replace lost retinal neurons.

A promising treatment avenue is to investigate vertebrates that possess an innate ability for retinal regeneration, such as the zebrafish, frog, and chick (Fischer and Reh 2001, Vergara and Del Rio-Tsonis 2009, Barbosa-Sabanero, Hoffmann et al. 2012, Wan and Goldman 2016, Todd and Reh 2022). One important discovery was the identification of the Müller glia (MG) as a cellular source of retinal regeneration (Fischer and Reh 2001, Yurco and Cameron 2005, Bernardos, Barthel et al. 2007, Garcia-Garcia, Vidal-Gil et al. 2024). In healthy retinas, MG are primary cellular mediators of synaptic, vascular, and structural support (Newman and Reichenbach 1996, Bringmann, Pannicke et al. 2006). Following retinal damage in zebrafish, the MG dedifferentiate and asymmetrically divide to produce progenitor-like daughter cells that will differentiate into healthy, functional neurons (Yurco and Cameron 2005, Bringmann, Iandiev et al. 2009). In contrast, MG regenerative potential in mammals is limited; in lieu of proliferation and neurogenesis, MG undergo a gliotic response resulting in inflammation, fibrosis, and a glial scar (Conedera, Pousa et al. 2021, Jui and Goldman 2024, Taylor, El-Hodiri et al. 2025). This glial scar has been shown to aid in the release of pro-inflammatory factors that can negatively impact neuronal function (Moeendarbary, Weber et al. 2017).

Through multiomic and candidate gene analyses, several key factors associated with the retinal regeneration response have been identified (Hoang, Wang et al. 2020, Celotto, Rost et al. 2023). For example, the proneural transcription factor *Ascl1* is required for retinal regeneration in zebrafish (Fausett, Gumerson et al. 2008, Ramachandran, Fausett et al. 2015) and forced expression of *Ascl1* in poorly regenerative laboratory mice promotes MG proliferation (Pollak, Wilken et al. 2013, Chanda, Ang et al. 2014). General pro-regenerative factors such as Sox2 and Oct4, and activators of MG-derived RGC generation, such as Atoh1/7, Isl1, and Pou4f2, have been identified (Lust, Sinn et al. 2016, Gorsuch, Lahne et al. 2017, Brodie-Kommit, Clark et al. 2021, Todd, Jenkins et al. 2022). Additionally, inhibition of Notch signaling and NFI factors promotes neurogenesis in the mammalian retina (Le, Vu et al. 2024). While much has been learned from these studies, identifying a mammal with an endogenous capacity for neural repair could further regenerative medicine approaches in the retina.

Spiny mice (*Acomys*) are small desert rodents that are an emerging model in the field of regeneration. It has been reported that *Acomys* can fully regenerate every component of their dorsal skin, an ability that is extremely rare in mammals (Seifert, Kiama et al. 2012). Subsequent studies reported enhanced regenerative capacity in other organs and tissues, including ear pinna regeneration, scarless kidney repair, enhanced cardiac recovery, and importantly, functional spinal cord regeneration (Gawriluk, Simkin et al. 2016, Matias Santos, Rita et al. 2016, Jiang, Harn et al. 2019, Yoon, Cho et al. 2020, Koopmans, van Beijnum et al. 2021, Peng, Shindo et al. 2021). After spinal cord injury, *Acomys* regain the ability to walk, even after a second injury, while *Mus* do not. This response is associated with low fibrosis and a reduced expression of gliotic markers compared to *Mus* (Streeter, Sunshine et al. 2020, Nogueira-Rodrigues, Leite et al. 2022). These findings led us to ask whether *Acomys* might also possesses the capacity for retinal regeneration.

Here we provide the first detailed investigation of how *Acomys* respond to inner retinal damage compared with the well characterized non-regenerative injury response of *Mus musculus* (*Mus*). Our data show that *Acomys* mount a novel, pro-repair response after acute retinal damage, characterized by a robust immune response with low inflammation and gliosis, glial proliferation, upregulation of genes associated with retinal regeneration, and recovery of retinal ganglion cells.

## Materials and Methods

### Animal Care

*Acomys dimidiatus;* (referred to as *Acomys cahirinus* in some previous reports) and outbred laboratory mice (*Mus musculus*; ND4, Envigo) were housed in our animal housing facility at the University of Kentucky, Lexington, KY. The ND4 Swiss Webster mouse line was used as a control for this study because it represents an outbred *Mus* line, making it an appropriate comparison with outbred *Acomys*. All species were maintained on 14% mouse chow (Teklad Global 2014, Harlan Laboratories); *Acomys* also received sunflower seeds. Animals were exposed to natural light through large windows (approximately 12L:12D light cycle). Both males and females of breeding age (6-12 months old) were utilized for all experiments. All procedures were carried out in accordance with the guidelines established by the University of Kentucky Institutional Animal Care and Use Committee (Protocol #2019-3254), and with the guidelines established by the ARVO Statement for the Use of Animals in Ophthalmic and Vision Research.

### Retinal Damage

Animals were anesthetized using a mix of isoflurane gas and oxygen. One retina per animal was damaged via intravitreal injection of 100 mM NMDA (cat. #M3262, Sigma, St. Louis, MO); the other eye was injected with sterile saline. The injection volume was 1µl for *Mus* and 3µl for *Acomys* (to account for eye size differences between the two species); injections were performed using a micro-syringe with a 33g needle (cat. #65460-03, Hamilton Company, Nevada, USA). Animals were allowed to recover until experimental endpoints. Animals were then sacrificed and tissue collected as described below.

### Tissue collection, histology and immunohistochemistry

Animals were euthanized using a mixture of isoflurane gas and oxygen and eyes were enucleated with the cornea removed. Eye cups, including the retina, were fixed with 4% paraformaldehyde for four hours at room temperature. General eye and retinal health were carefully inspected and animals with obvious abnormalities were excluded from the study. Retinal dissection methods and primary cell antibody dilutions were previously identified and optimized for *Acomys* (Bills, Seifert et al. 2024). For immunohistochemistry, tissues were prepared and cryoprotected by submersion in 10%, followed by 30% sucrose, then embedded in Optimal Cutting Temperature compound (cat. #65460-03, Sakura Finetek, CA), frozen, and sectioned at 10μm thickness. Sections were utilized for immunohistochemical processing as follows: cryosections were rinsed in PBS and post-fixed with 1% PFA for 10 minutes and subjected to antigen retrieval or then washed extensively in PBS/Tween-20. All washes occurred for 5 minutes each in triplicate unless otherwise noted. To improve antigen retrieval, some slides were incubated in citrate buffer (10 mM; pH 6.0) for 20 minutes at 96° C then cooled to room temperature (∼60 minutes). Sections were then blocked for a minimum of 60 minutes with blocking reagent made with PBS/Tween 20 or PBS 0.1M 0.3% Triton X-100, plus 3% BSA, then incubated overnight (minimum of 16 hours) with the primary antibody diluted in blocking reagent. The following day, slides were washed with PBS/Tween-20, exposed for 60 minutes to appropriate secondary antibodies (diluted in blocking reagent) away from light, washed again with PBS and then counter-stained with nuclear Hoechst (Invitrogen Waltham, MA). Slides were then washed with PBS and mounted with a 50% glycerol solution, or Vectashield antifade mounting solution (cat. #65460-03, Vector Laboratories Newark, CA.) and imaged. A list of antibodies and dilutions can be found in Table 1. Control labeling was performed without primary antibodies. All steps were carried out at room temperature unless otherwise noted. Retinal flat mounts were prepared by fixing enucleated eyes in 4% PFA for four hours then washed in PBS overnight at 4° C. The following day, the retinas were dissected and cut at the four corners to lay the tissue flat. Parafilm was used to incubate and wash the retinas and to keep the tissue from sticking. EdU labeling protocol was followed (detailed below), with 1-hour incubations at room temperature in the reaction mixture. Flat-mounted retinas were mounted on glass slides using iSpacer tissue spacers (SunJin Lab, Hsinchu City, Taiwan) and Vectashield mounting media.

**Table 1.**

| **Antibody/Assay** | **Manufacturer** | **Catalog #** | **Dilution** | **Application** |
|---|---|---|---|---|
| TUNEL | Millipore | S7165 | Per instructions | Per instructions |
| PCNA | ThermoFisher | MA5-11358 | 1:1000 | IHC |
| RBPMS | ThermoFisher | PA5-31231 | 1:100 | IHC |
| BRN3a | Abcam | ab245230 | 1:100 | IHC |
| Sox9 | Abcam | ab185966 | 1:250 | IHC |
| Gl Syn E-4 | Santa Cruz | Sc-74430 | 1:250 | IHC |
| ASCL1 | ThermoFisher | PA5-40527 | 1:100 | IHC |
| Iba1 | labchem - wako | 019-19741 | 1:500 | IHC |
| Iba1 | labchem - wako | 016-20001 | 1:1000 | WB |
| GFAP | Abcam | ab4674 | 1:1000 IHC / 1/5000 WB | IHC; WB |
| Vinculin | Boster Bio | PA1781 | 1:1000 | WB |
| Donkey anti-RB IgG AF 680 | ThermoFisher | A32802 | 1:2500 | WB |
| Donkey anti-Ck IgY FITC | ThermoFisher | SA1-72000 | 1:2500 | WB |
| Donkey anti-Ms Cy5 | Jackson Immuno Labs | 715-175-150 | 1:200 | IHC |
| Donkey anti-RB Cy5 | Jackson Immuno Labs | 711-175-152 | 1:200 | IHC |
| Goat anti-Ms 488 | ThermoFisher | A-11001 | 1:1000 | IHC |
| Goat anti-Rb 488 | ThermoFisher | A-11008 | 1:1000 | IHC |

### Terminal deoxynucleotidyl transferase dUTP nick end labeling (TUNEL)

To identify dying cells that contained fragmented DNA, the TUNEL assay was used. We used an *In Situ* Cell Death Kit (TMR red; cat. #S7165, Sigma-Aldrich), following the manufacturer’s instructions.

### Labeling for EdU

The thymidine analog 5-ethynyl-2’-deoxyuridine (EdU) was used to visualize cell proliferation. 10mM EdU (cat. #TCE1057, VWR), 2mg/ml was injected intraperitoneally each day until 10 dpi. For timepoints between 1-10 dpi, on the day of sacrifice animals were injected three times, spaced three hours apart. For timepoints between 14-56 dpi, EdU was injected once daily from 5-10 dpi. Click-it chemistry was utilized to detect the incorporation of EdU into proliferating cells. Immunolabeled tissue sections underwent two rounds of EdU labeling as follows: sections were washed and permeabilized with PBS containing 0.01% Triton X-100 in PBS for 10 minutes, followed by a 30-minute incubation at room temperature in 2M Tris, 50 mM CuSO_4_, Alexa Fluor-488 or -647 Azide (cat.# A10266, cat# A10277, Thermo Fisher Scientific), and 0.5M ascorbic acid in dH_2_O. Sections then underwent three washes with PBS/Tween 20, followed by three washes in PBS. Slides were then either mounted for imaging and analysis or blocked for IHC.

### Cell counting quantifications

Imaging was performed on a Nikon Eclipse Ti-U inverted fluorescent microscope (Nikon Instruments, Melville, NY) or a Leica SP8 DLS confocal microscope (Leica Microsystems, Buffalo Grove, IL). Flat mounted retinas were imaged using a Nikon Eclipse Ti2 Scanning Disc Confocal. To control for differences in eye size, cell counts per individual represent an average of counts taken from four separate 1000μm-wide tissue regions evenly spaced across the retina and within 3000μm of the optic nerve head. EdU+Sox9+ and Edu+ Brn3a+ cell quantification graphs are presented as a total number of cells detected per animal. A minimum of 12 regions total from at least three individuals were sampled from both species at each timepoint. All counts and measurements were performed on retinal cryosections containing an optic nerve as a landmark. Retinal measurements and cell quantification were performed using either ImageJ (https://imagej.nih.gov/ij/) or Photoshop 6.0 software (Adobe, San Jose, CA). GFAP fluorescent quantification was performed using Image J software. Total fluorescence intensity was calculated with the corrected total fluorescence formula: Integrated Density – (Area of Selections x Mean Background Intensity).

### Western Blot

Protein was extracted from individual retinas from each adult animal by homogenization in RIPA buffer and cOmplete™ Mini Protease Inhibitor Cocktail tablets (cat. # 11836153001, Roche). Following extraction, protein was quantified using a Bradford assay (cat. #E530-1L, VWR). For the western blot, 40 µg of protein from each sample was loaded onto a pre-cast gel (Bio-Rad) and run to separate proteins by size, then transferred to a nitrocellulose membrane for 90 minutes at 120V on ice. The membrane was blocked for 1 hour at room temperature while in a blocking buffer with 2% Fish Gelatin and 5% non-fat dry milk, then incubated overnight at 4°C with select primary antibodies (Table 1). Membranes were then incubated in appropriate secondary antibodies (Table 1) at room temperature for 1 hour, washed for 30 minutes, and imaged. Pixel intensity for each band was measured using equally sized regions of interest and normalized to Vinculin bands using ImageJ/Fiji.

### Nuclei isolation and single nuclei RNA-Sequencing (snRNA-seq)

Retina tissue was isolated from *Acomys* at selected timepoints post injury and flash frozen to preserve cell expression. Samples were a pool of one male and one female retina, replicates were n=1 for timepoints 3 hpi, 12 hpi, 2 dpi, and 10 dpi and n=2 for control, 1, 6, 8, and 21 dpi. Cell nuclei were extracted from frozen retinal tissues according to 10x Multiome ATAC + Gene Expression (GEX) protocol (CGOOO338) with some modifications. Briefly, frozen retinal tissues were lysed in 400 ml of 0.1X ice-cold lysis buffer in a 1.5ml tube using a pestle and incubated on ice for 6 minutes. Wash buffer (1ml) was added, and lysates were run through a 70mm filter and then a 40um filter. Nuclei were centrifuged at 500g for 5min at 40C, washed 2 times with washing buffer. Nuclei were resuspended in 500ul PBS with 1% BSA and 0.5U/ml RNAse inhibitor at a concentration of ∼3000–5000 nuclei/ml. Nuclei (∼15k) then were loaded onto 10x Genomic Chromium Controller, with a target number of ∼10 K nuclei per sample. RNA library was prepared according to the 10x Genomics Gene Expression protocol and subjected for Illumina NovaSeq sequencing at ∼500 million reads per library. Sequencing data were processed through Cell Ranger v10.0 (10x Genomics) count pipeline using the default parameters. The results from Cell Ranger v10.0 count analyses were then aggregated with Cell Ranger v10.0 aggr pipeline using default parameters. The custom reference for Cell Ranger v10.0 was built using the Cell Ranger v10.0 mkref pipeline with *Acomys dimidiatus* (GCA_907164435.1) reference assembly FASTA file and corresponding gene annotations file. Differential gene expression analysis and data visualization were performed using Loupe Browser (10x Genomics) v9.0. Heatmaps were generated using Morpheus (https://software.broadinstitute.org/morpheus). Go term analysis was performed with ShinyGO version0.86.0, FDR cutoff <0.05 against *Mus musculus* genome, https://bioinformatics.sdstate.edu/go//. *Mus* transcriptome expression pattern data was obtained from previously published scRNA-sequencing datasets of *Mus* after NMDA retinal damage (Hoang, Wang et al. 2020); data were clustered and annotated with identical markers as *Acomys* to isolate MG and microglia cell populations. Resources to generate Loupe Browser (cloupe) files were downloaded from https://github.com/jiewwwang/Single-cell-retinal-regeneration, and http://bioinfo.wilmer.jhu.edu/jiewang/scRNAseq/Count_matrix/, and data processing performed using Seurat and LoupeR (Jiang, Tan et al. 2026).

### Statistical analysis

All data are presented as the mean +/- standard error. All statistical analyses were performed using R (Version 4.5.2; R Core Team, 2025), RStudio (Version 2025.09.2+418; Posit Team 2025). Data were analyzed using linear mixed-effects models with two-way or three-way factorial designs, including species, treatment, and time. ANOVA was used to assess the significance of fixed effects and their interactions. When significant effects were identified, Tukey-adjusted post hoc comparisons were performed. A p value < 0.05 was considered statistically significant (p < 0.001***, p < 0.01**, p < 0.05*). Graphs were made using the ggplot2^4^ package in R.

## Results

### RGC density recovers in *Acomys* retinas following NMDA-induced cell loss

To characterize how *Acomys* and *Mus* respond to acute retinal damage, we intravitreally injected NMDA into one eye of both species and analyzed retinal cell density and apoptosis at various timepoints after damage (Fig. 1A). NMDA causes apoptosis of ganglion and amacrine cells via excessive glutamate receptor stimulation and is a well-documented method to induce inner retinal damage (Seitz and Tamm 2013). Apoptotic cells were visualized with TUNEL-staining; TUNEL+ cells were observed in both species throughout the ganglion cell layer (GCL) and proximal portion of the inner nuclear layer (INL), consistent with the location of RGCs and amacrine cells (Fig. 1B). The density of TUNEL+ cells increased at 1 dpi and began to taper off by 3 dpi, as the dying cells were cleared from both the INL and GCL (Fig. 1C; three-way ANOVA: INL, significant main effects: treatment (F = 540.82, *P* < 0.0001) and time (F = 75.68, *P* < 0.0001), significant interactions: species × treatment (F = 4.87, *P* = 0.029) and treatment × time (F = 264.44, *P* < 0.0001); GCL, significant main effects: species (F=9.49, P=0.009), time (F=51.17, P<0.0001) and treatment (F=473.49, P<0.0001), significant interactions: species x treatment (F=32.08, P<0.0001) and treatment x time (F=145.76, P<0.0001)). The increase in apoptotic cells was accompanied by a significantly decreased density of RGCs positive for the ganglion cell marker RBPMS (Fig. 1D-E, Fig. S1A-B; three-way ANOVA, significant main effects: treatment (F=573.91, P<0.0001), significant interactions: species x treatment (F= 12.96 x P<0.0001)). There was an immediate decrease in RGCs in both species after injury and by 4 dpi, *Mus* had lost approximately 75% and *Acomys* around 90% of the RGCs. Importantly, the density of Hoechst-stained nuclei in the GCL was significantly reduced in both species following NMDA damage (Fig. S1B), confirming that the absence of RBPMS+ expression was truly due to cell loss. Interestingly, although we observed an increase of TUNEL+ cells in the INL of *Acomys* retinas following NMDA injection (Fig. 1C), this was not accompanied by a significant decrease in amacrine cell density by 4 dpi (quantified with the amacrine cell marker Calretinin and by nuclei counts; Fig. S1C-D). Therefore, for the remainder of this study we focused on the RGC response to retinal damage.

**Figure 1:**
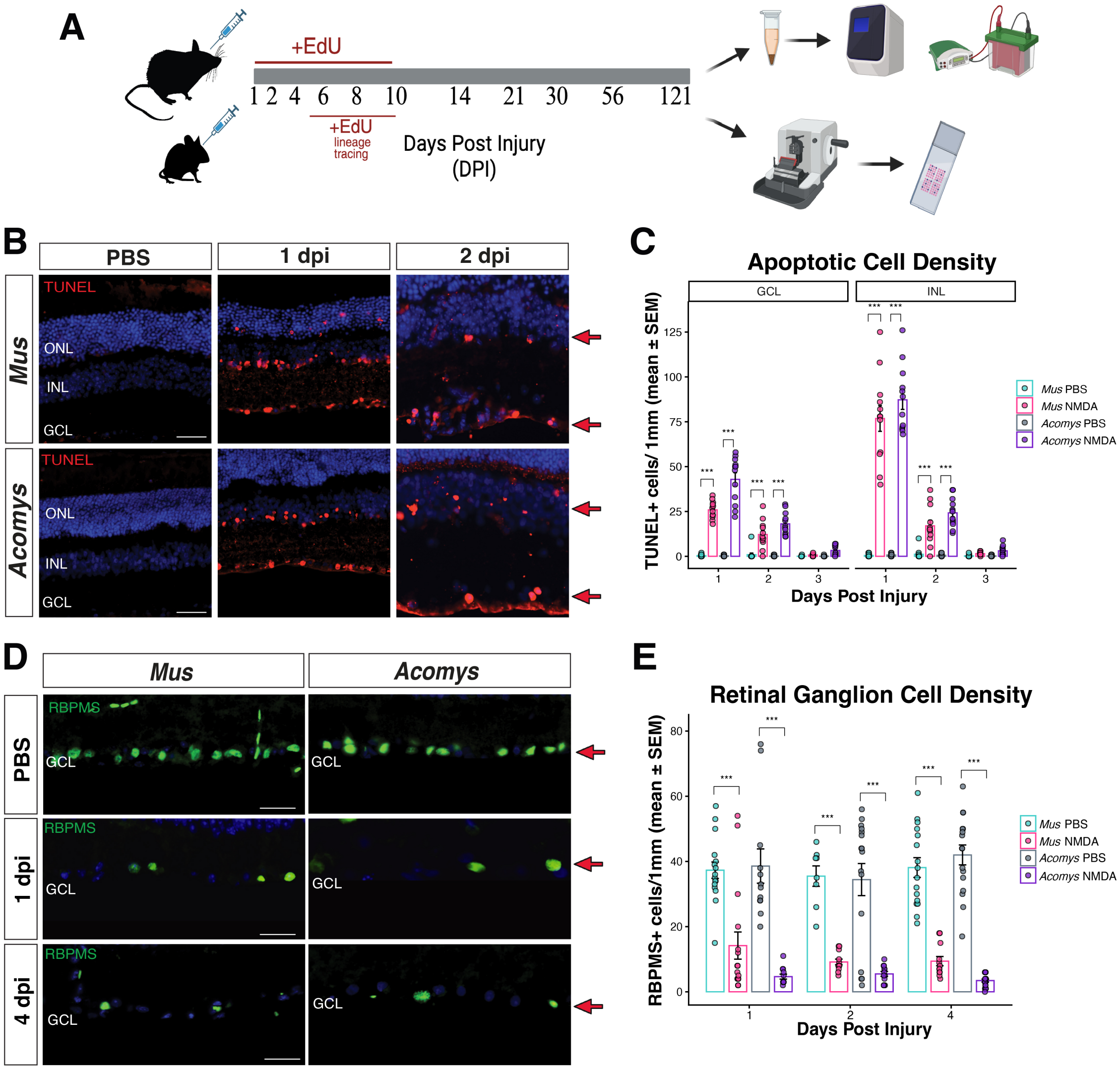
*Acomys* respond to retinal damage with increased TUNEL+ cells and RGC loss. (A) Schematic depicting the experimental design of NMDA acute retinal damage (schematic constructed using BioRender software, 2026). (B) TUNEL-positive apoptotic cells (red) in the INL and GCL in PBS injected retinas versus NMDA injected retinas in *Acomys* and *Mus*. (C) Quantification of TUNEL-positive cells shows significant increase in apoptotic cells in the INL of *Acomys* and *Mus* (3-way ANOVA, significant effects: treatment and time, F = 540.82, *P* < 0.0001, F = 75.68, *P* < 0.0001, significant interactions: species × treatment, F = 4.87, *P* = 0.029, and treatment × time, F = 264.44, *P* < 0.0001), and GCL of *Acomys* and *Mus* (three-way ANOVA, significant main effects: species, F=9.49, P=0.009, time, F=51.17, P<0.0001, and treatment, F=473.49, P<0.0001, significant interactions: species x treatment, F=32.08, P<0.0001, and treatment x time, F=145.76, P<0.0001). n=4 for all. (D) Immunolabeling for RBPMS (green) depicting mature RGCs in PBS injected versus NMDA injected retinas in both species. (E) quantification of reduction in RBPMS+ cells for *Acomys* and *Mus* (3-way ANOVA, significant effects: treatment, F=573.91, P<0.0001, significant interactions: species x treatment, F= 12.96 x P<0.0001). n=4 for all. Abbreviations are as follows: ONL, outer nuclear layer; INL, inner nuclear layer; GCL, ganglion cell layer. Scale bars = 50 μm for all panels. p < 0.001***, p < 0.01**, p < 0.05*

To gain more insight into the *Acomys* NMDA injury response, gene expression across retinal cell types was assessed via snRNA-sequencing from *Acomys* retinas (Fig. 2). Previously published datasets have described the response to NMDA damage in *Mus* and zebrafish (Hoang, Wang et al. 2020, Celotto, Rost et al. 2023) but the transcriptomic changes in repsonse to retinal damage in *Acomys* have not been expolored. Nuclei were isolated from *Acomys* uninjured retinas (control) and from retinas subjected to NMDA damage at various timepoints post injury (3 and 12 hpi, and 1, 2, 6, 8, 10, and 21 dpi) and prepped for library generation and sequencing (Fig. 2A, and Methods). A total of 405,515 cells were sequenced and cells clustered by retinal cell type with marker genes previously established from published studies in several vertebrate species (Lukowski, Lo et al. 2019, Cowan, Renner et al. 2020, Hoang, Wang et al. 2020, Hahn, Monavarfeshani et al. 2023, Vidal-Vazquez, Hernandez-Nunez et al. 2025). Examining gene expression across the retina after injury revealed 1279 rapidly induced genes and 800 late indued genes in response to NMDA damage in *Acomys* (Fig. 2E). After injury, expression of genes commonly associated with cellular death and apoptosis began to increase in *Acomys*. Heatmap representation of apoptotic genes FAS, PARP1 and BAX highlighted increased expression of all three genes, and a violin plot of BAX showed the immediate increase by 3 hpi (Fig. 2F-G). Our snRNA-Seq data also confirmed the NMDA-induced loss of RGCs. RGC gene markers NEFM, RBPMS, and THY1 all decreased in expression by 12 hpi (Fig. 2H); a violin plot of RBPMS highlights the significant reduction in expression of this RGC marker (Fig. 2I). Taken together, our data show that in *Acomys,* like *Mus,* acute retinal damage with NMDA causes RGC apoptosis and cell loss.

**Figure 2:**
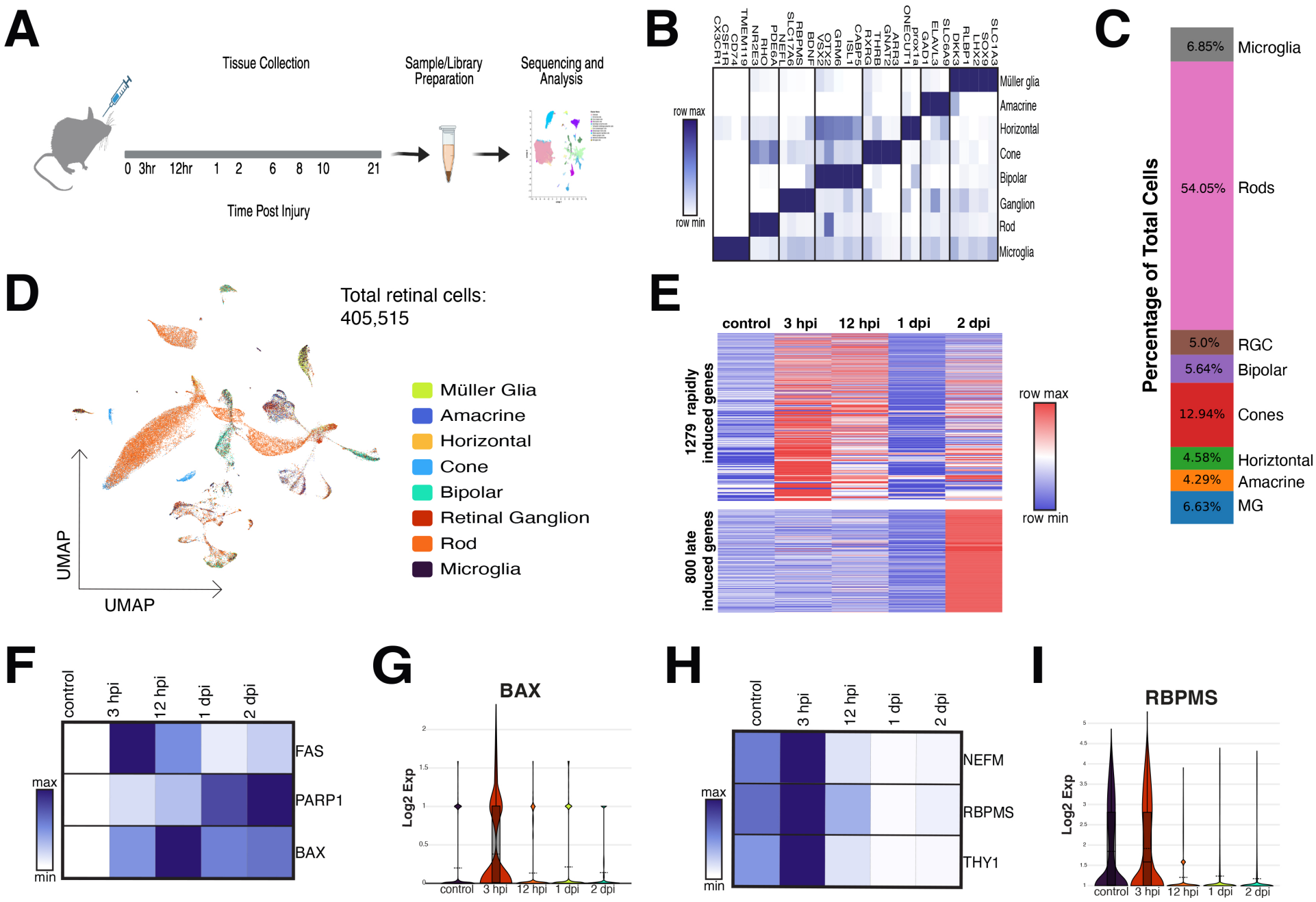
snRNA sequencing of *Acomys* retinas post NMDA retinal damage. (A) Schematic of injury and collection protocol for snRNA sequencing samples of *Acomys* retina 0-21 dpi (schematic constructed using BioRender software, 2026). (B) snRNA-seq expression of cell-type specific markers used to cluster retinal cell type in *Acomys* control retinas. (C) Cell type proportions in control retinas in *Acomy*s. (D) Cell-type clustering of retinal cells in control retinas in *Acomys* grouped by gene expression and retinal cell type. (E) Expression patterns in *Acomys* show 1279 rapidly induced genes and 800 late induced genes in response to retinal damage. (F) snRNA-seq expression of markers associated with cell death in *Acomys* retinas 0-2 dpi. (G) Violin plots showing increased BAX expression in *Acomys* RGCs starting at 3 hpi. (H) snRNA-seq expression of markers associated with mature RGCs in *Acomys* retinas 0-2 dpi. (I) Violin plot showing decreased expression of RBPMS by 12 hpi in RGCs.

However, in contrast to *Mus*, we observed an increase in *Acomys* RGC density by 121 dpi (4 months after NMDA damage). Immunolabeling for RBPMS revealed significantly higher numbers of *Acomys* RGCs were detected at 121 dpi compared to 2 and 4 dpi, although there was some variation across animals (Fig. 3A-B; two-way ANOVA, significant main effects: treatment (F=631.32, P<0.0001), significant interactions: treatment x time (F=2.181, P=0.02); Tukey HSD post hoc comparisons test revealed significant differences for 121 dpi compared to 2 dpi (p =0 .01) and 4 dpi group (p = 0.04)). In contrast, *Mus* RGC density did not significantly increase throughout the post-injury time course (Fig. 3C, Fig. S1A; two-way ANOVA, significant main effects: treatment (F=717.91, P<0.0001), significant interactions: treatment x time (F=2.39, P=0.02), but no significant difference between timepoints), consistent with previously published studies (Christensen, Lu et al. 2019, Vidal-Villegas, Di Pierdomenico et al. 2019).

**Figure 3:**
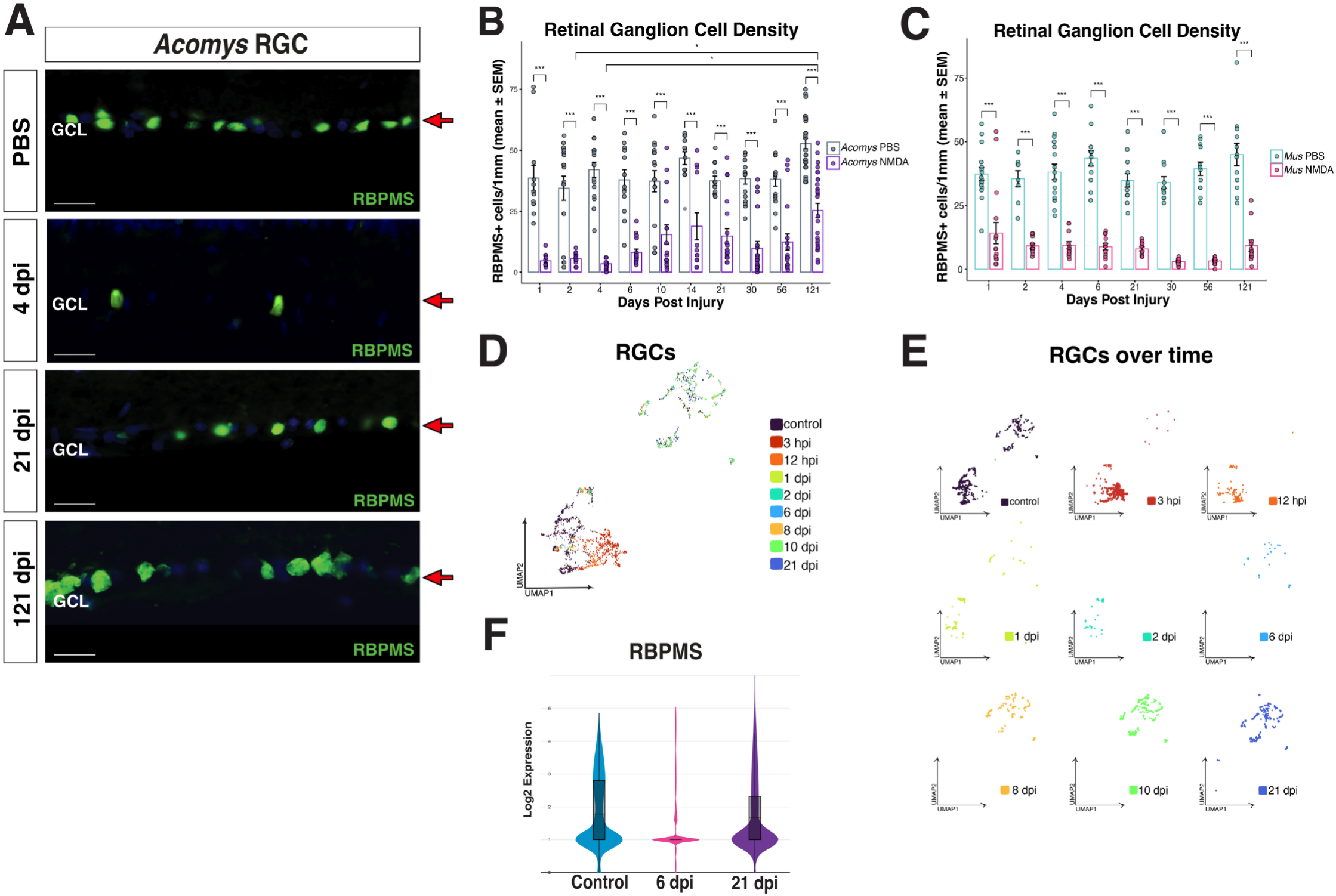
*Acomys* RGCs recover after NMDA damage. (A) Immunolabeling for mature RGCs with RBPMS (green) in PBS injected versus NMDA injected retinas in A*comys* and (B) quantification of RBPMS+ cell density in *Acomys* (two-way ANOVA, significant main effects: treatment, F=631.32, P<0.0001, significant interactions: treatment x time, F=2.181, P=0.02). n=4-7. (C) quantification of RBPMS+ cell density in *Mus* (two-way ANOVA, significant main effects: treatment, F=717.91, P<0.0001, significant interactions: treatment x time, F=2.39, P=0.02). n=3-5. (D) UMAP clustering of RBPMS+ RGC population. (E) UMAP clustering of RBPMS+ RGCs subclustered and separated by time. (F) snRNA-seq expression of RBPMS in *Acomys* retinas at 0, 6, and 21 dpi. Abbreviations are as follows: GCL, ganglion cell layer. Scale bar = 50 μm for panel A. p < 0.001***, p < 0.01**, p < 0.05*.

Exploring the RGC population in our *Acomys* snRNA-sequencing data revealed distinct populations of RBPMS expressing RGCs (Fig. 3D). Sub-clustering the RGCs by time confirmed that a small population of RGCs that were lost at 12 hpi recovered starting at 8 dpi (Fig. 3E). Furthermore, a violin plot showed a recovery of RBPMS expression by 21 dpi (Fig. 3F). Taken together, these data suggest that unlike *Mus*, *Acomys* retinas can recover a population of RBPMS+ RGCs following NMDA-induced inner retinal damage.

### NMDA damage induces retinal cell proliferation in *Acomys*

In most vertebrates capable of retinal regeneration, acute damage is followed by a significant increase in cell proliferation that can lead to neurogenesis. In contrast, in mammals such as *Mus*, there is limited cell proliferation after retinal damage (Karl, Hayes et al. 2008, Loffler, Schafer et al. 2015). We compared the extent of cell proliferation in the retina after 100mM NMDA damage in *Mus* and *Acomys* by detecting EdU incorporation (see Fig. 1A and Methods for timing of EdU exposure). There was an increase of EdU+ cells in both species through 2 dpi, reaching statistical significance in *Acomys* but not in *Mus* (Fig. 4A-C; three-way ANOVA, significant main effects: species (F=50.7, P<0.0001), treatment (F= 46.406, P<0.0001), time (F=10.14, P=0.0001), significant interactions: species x time (F=11.17, P=<0.001), species x treatment (F=45.36, P<0.0001), treatment x time (F=13.89, P=0.0001) and species x time x treatment (F=10.94, P<0.0001)). EdU+ cells were observed throughout the GCL, the INL, and the inner plexiform layer (Fig. 4A). By 6 dpi and through the later timepoints, there was a significant increase in EdU+ cells in *Acomys* compared to *Mus* which appeared to peak at 8 dpi but remained elevated even at 30 dpi (Fig. 4B). Imaging of flat-mounted retinas confirmed the appearance of EdU+ cells in both species at 2 and 8 dpi throughout the retina. Magnified regions of interest highlight the significant increase in *Acomys* compared to *Mus* at both 2 and 8 dpi even more so than what was visible in the EdU-labeled tissue sections (Fig. 4C). Large EdU+ cells were seen across the retina at 2 dpi in *Acomys*, while by 8 dpi some EdU+ cells appeared smaller and dimmer, although they were significant in number overall (Fig. 4C). Taken together these results demonstrate that in *Acomys,* there is a significant increase in cell proliferation following NMDA retinal damage.

**Figure 4:**
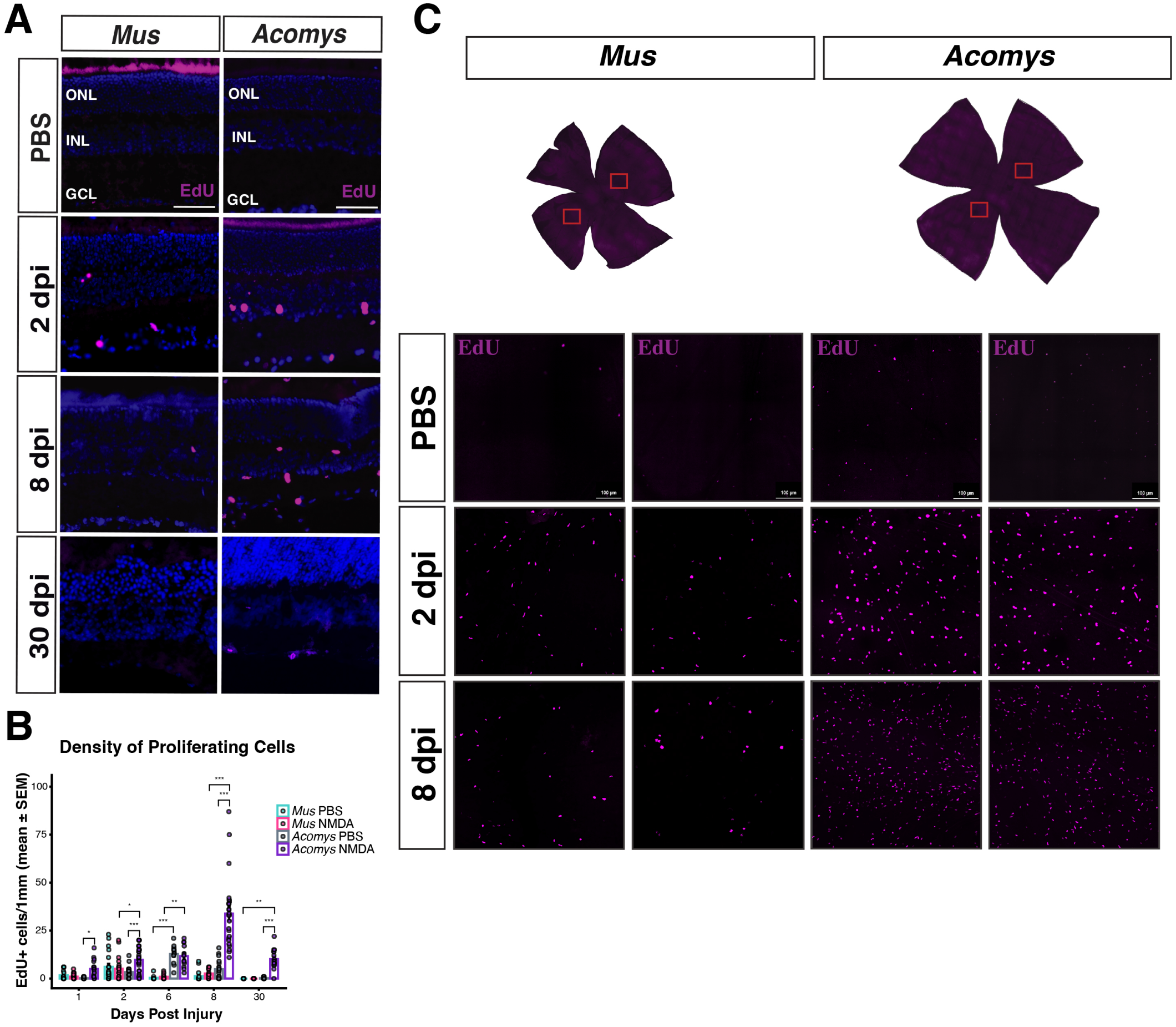
*Acomys* respond to acute retinal injury with a significant increase in cell proliferation. (A) Representative images of EdU labeling (purple) in PBS injected versus NMDA injected retinas in both species (B) quantification of EdU+ cell density in PBS injected versus NMDA injected retinas in both species (three-way ANOVA, significant main effects: species, F=50.7, P<0.0001, treatment, F= 46.406, P<0.0001, time, F=10.14, P<0.0001, significant interactions: species x time, F=11.17, P<0.001, species x treatment, F=45.36, P<0.0001, treatment x time, F=13.89, P<0.0001, and species x time x treatment, F=10.94, P<0.0001). n= 3-4 for *Mus* and n=4-7 for *Acomys.* (C) Flat mount images of whole retina from *Acomys* and *Mus* showing EdU+ cells (purple) in PBS injected versus NMDA injected retinas at 2 and 8 dpi. (D) UMAP clustering of total retinal cells with overlayed time. Abbreviations are as follows: ONL, outer nuclear layer; INL, inner nuclear layer; GCL, ganglion cell layer. Scale bar = 50 μm for panel A and 100 μm for panel C. p < 0.001***, p < 0.01**, p < 0.05*.

### Retinal damage induces activation and proliferation of Müller glial in *Acomys*

In both regenerating and non-regenerating species, acute retinal damage causes the MG to become reactive and undergo morphological and transcriptional changes (Hoang, Wang et al. 2020). Additionally, in many vertebrates that can regenerate their retinas after injury, the principal source for proliferating progenitor cells and neuronal replacement are the MG (Lenkowski and Raymond 2014). To determine whether a similar phenomenon occurs in the *Acomys* retina following NMDA damage, we assessed the responses of the MG after injury. Proliferating cell nuclear antigen (PCNA) is an indicator of MG activation and early-phase initiation of proliferation (Ju, Kim et al. 2000). Using immunohistochemistry for Sox9 (which labels MG cell bodies) and PCNA, we observed a significantly higher number of PCNA+ MG in *Acomys* than in *Mus* after NMDA damage, indicating that *Acomys* MG are becoming active and initiating cell cycle progression (Fig. 5A, Fig. S2A; three-way ANOVA, significant main effects: species (F=9.42, P=0.007), treatment (F=57.93, P<0.0001), significant interactions: species x treatment (F=52.75, P<0.0001), treatment x time (F=3.389, P=0.2) and species x treatment x time (F=4.66, P=0.01)). Furthermore, co-labeling for EdU and Sox9 revealed a population of proliferating MG in *Acomys* starting at 2 dpi (Fig. 5B-C). Quantification of EdU-positive MG indicated a modest but significant increase in *Acomys* following NMDA damage (Fig. 5C; two-way ANOVA, significant main effects: treatment (F=12.477, P<0.001), time (F=3.132, P=0.007), significant interactions: treatment x time (F=3.042, P=0.008)). EdU+ MG cells were rarely detected in *Mus* following NMDA damage (not shown). Additionally, in *Acomys* retinas, the density of MG was increased after injury relative to controls and remained elevated at 121 dpi (Fig. S2B). These data suggest that some *Acomys* MG undergo a proliferative response to NMDA retinal damage.

**Figure 5:**
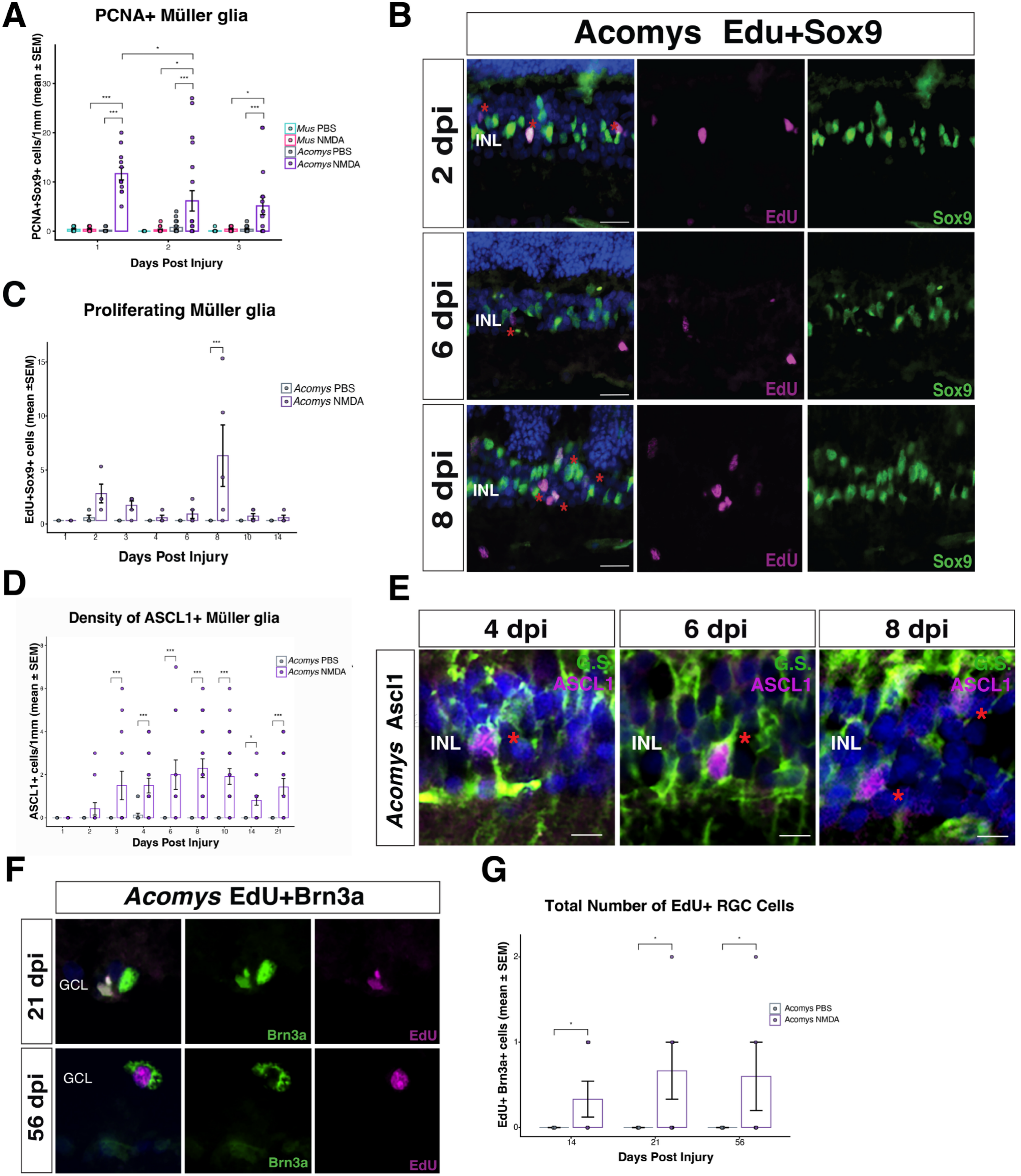
Müller glia activate and proliferate after retinal damage in *Acomys*. (A) Quantification of PCNA+SOX9+ cells from PBS injected versus NMDA injected retinas in both species (three-way ANOVA, significant main effects: species, F=9.42, P=0.007, treatment, F=57.93, P<0.0001, significant interactions: species x treatment, F=52.75, P<0.0001, treatment x time, F=3.389, P=0.2, and species x treatment x time, F=4.66, P=0.01). n=3 for *Mus* and n=4-6 for *Acomys*. (B) Representative images of EdU+ (purple) and SOX9+ (green) NMDA injected *Acomys* retinas at 8 dpi. (C) Quantification of EdU+SOX9+ cells of PBS injected versus NMDA injected *Acomys* retinas (two-way ANOVA, significant main effects: treatment, F=12.477, P<0.001, and time, F=3.132, P=0.007, significant interactions: treatment x time, F=3.042, P=0.008). n=3-5. (D) Quantification of ASCL1+ GS+ cells in PBS injected versus NMDA injected *Acomys* retinas (two-way AVOVA, significant main effects: treatment, F=99.37, P<0.0001, significant interactions: treatment x time, F=3.85, P<0.001). n=3-5. (E) Representative immunolabeled images of ASCL1+ (purple) and glutamate synthetase (GS)+ (green) Müller glia in *Acomys* NMDA injected retinas at 4, 6 and 8 dpi. (F) Enlarged representative images of EdU+ (purple) and BRN3a+ (green) cells in *Acomys* NMDA injected retinas. (G) Quantification of EdU+ BRN3a+ cells in PBS injected versus NMDA injected *Acomys* retinas (two-way ANOVA, treatment, F=7.242, P=0.01). n=3-4. Abbreviations are as follows: INL, inner nuclear layer; GCL, ganglion cell layer. Scale bar = 20 μm. p < 0.001***, p < 0.01**, p < 0.05*.

The initial steps after retinal damage are crucial in determining the extent of a regenerative response, or lack thereof. In zebrafish, upregulation of the pro-neural factor *Ascl1* is required for retinal regeneration, whereas *Ascl1* is not upregulated following acute injury in *Mus* (Hoang, Wang et al. 2020). We performed immunolabeling with an ASCL1 antibody and observed several ASCL1+ cells in *Acomys* retinas following NMDA damage (Fig. 5D-E). The ASCL1+ cells were also positive for glutamine synthetase (GS), a marker of MG (Fig. 5E). Quantification revealed the highest number of ASCL1+ MG were present at 3 through 10 dpi (Fig. 5D; two-way AVOVA, significant main effects: treatment (F=99.37, P<0.0001), significant interactions: treatment x time (F=3.85, P<0.001)). In contrast, and in agreement with previous reports (Karl, Hayes et al. 2008), we detected no ASCL1+ cells in *Mus* after retinal injury (data not shown). We then co-labeled with EdU+ and RGC marker Brn3a to determine if any recovered RGC were progeny of proliferating cells. Interestingly, at 21 and 56 dpi, we observed a small number of Brn3a+ cells in the GCL that were also positive for EdU (Fig. 5F-G; two-way ANOVA (F=7.242, P=0.01)). Together these results indicate, after retinal injury, some *Acomys* MG respond by proliferating and upregulating the pro-neural factor Ascl1. Our results also suggest that some of the recovered RGC were progeny of previously dividing cells such as MG or microglia.

### Müller glia respond to inner retinal damage with transcriptional changes over time

To broaden our understanding of this retinal repair response, we interrogated our snRNA-Seq dataset for insight into the MG population. UMAP plots of the isolated MG cells subclustered by time showed distinct populations of MG across the time course, particularly early after damage (Fig. 6A). We then identified MG reactive states using known activation genes, such as *Yes-associated protein 1* (*Yap1)* and *High mobility group AT-hook1/2 (Hgma1/2)* (Fig. 6B). Stable *Hmga1/2* expression after injury can indicate MG reactivity and transition into a progenitor state in some species (Hoang, Wang et al. 2020, Lourenco, Brandao et al. 2021, Wei and Li 2022, Yin, Ge et al. 2024). Violin plots showed Hmga1/2 expression was elevated starting at 3 hpi through 2 dpi (Fig. 6C). Additionally, UMAP clustering identified expression of cell proliferation genes, such as *Cdk4*, *Ccnd1,* and *Mi67,* within the MG cell population (Fig. 6D). Violin plots revealed the peak average expression levels of these proliferative genes were from 12 hpi to 1 dpi (Fig. 6D). We also analyzed the MG clusters for markers of neurogenesis. In accordance with our IHC results, we detected increased expression of *Ascl1* in a small population of the MG nuclei (Fig. S2E). We also detected a modest increased expression of the multipotency factor *Sox2* in some MG after injury (Fig. S2E). Interestingly, there was minimal expression of regeneration genes *Atoh1* or *Atoh7* in this cluster (Fig. S2D). Genes associated with axon guidance and survival, such as *Dcc, Gap43,* and *Ntn1,* were upregulated in *Acomys* MG after NMDA damage (Fig. S2D). Taken together, these data suggest that *Acomys* MG become reactive after retinal damage and exhibit an increase in genes associated with cell proliferation, neural repair and potential neurogenesis.

**Figure 6:**
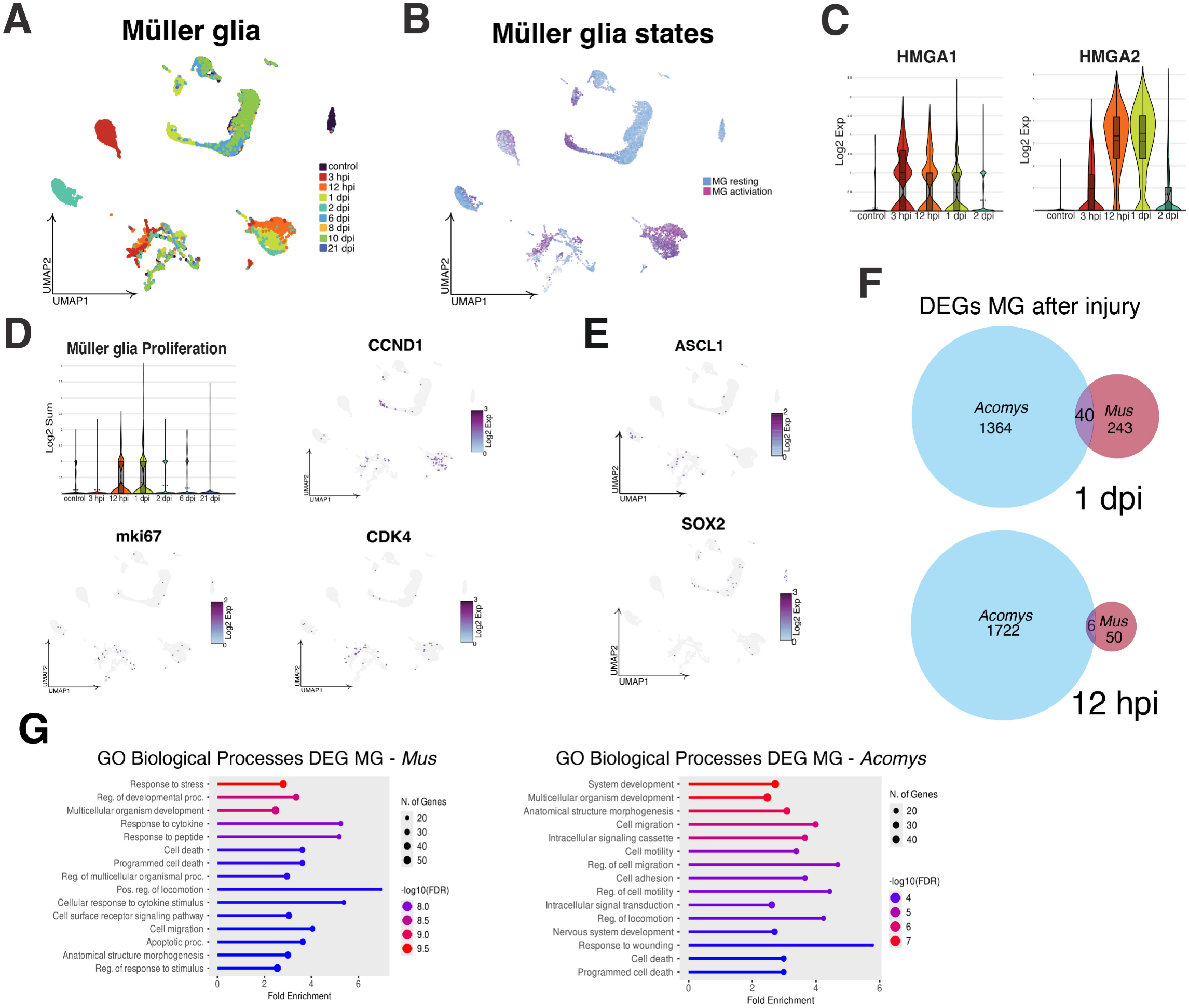
*Acomys* Müller glia undergo transcriptional changes after retinal damage. (A) snRNA-Seq UMAP cell-type plot of Müller glial cells in *Acomys* grouped by experimental timepoints 0-21 dpi. (B) UMAP plot of resting and activated MG post injury. (C) violin plots showing expression patterns of activation genes *Hmga1*, and *Hmga2* in *Acomys* retinas. (D) UMAP expression and violin plots of cell proliferation genes in *Acomys*. (E) UMAP expression plots of genes associated with neural reprogramming. (F) DEGs with a p-value <0.01 in MG in response to injury in *Acomys* and *Mus* retinas. (F) GO terms analysis for biological processes of top 100 DEGs in *Acomys* and *Mus* MG.

To better understand the response to damage in *Acomys* MG, we compared expression patterns of the MG injury response in our dataset to a previously published dataset in *Mus* after NMDA retinal damage (see Methods; (Hoang, Wang et al. 2020)). MG cell clusters were isolated in the same manner as described above, and differentially expressed genes were identified from both species. The response to retinal damage in *Acomys* appeared complex, with 1722 significant differentially expressed genes (DEGs) identified at 12 hpi, while only 50 were identified in *Mus* at the same time point (Fig. 6E). At 1 dpi, there were 1364 DEGs in *Acomys*, and *Mus* DEGs increased to 243 (Fig. 6E). The number of shared genes between the two species was small, with only 6 genes in common at 12 hpi and 40 overlapping genes at 1 dpi (Fig. 6F). Gene ontology (GO) analysis of the DEGs in *Acomys* vs. *Mus* MG highlighted development, morphogenesis, cell migration, wound healing, and cell death in *Acomys*, whereas *Mus* enriched pathways related to stress response, immune reaction, development, cell death, and cell migration (Fig. 6G). A heatmap of gene expression patterns during the first two days post injury across major injury response phases in *Acomys* and *Mus* revealed patterns of high expression of genes associated with inflammation and stress in *Mus* at 2 dpi (Fig. S2E), whereas these were not significantly elevated in *Acomys*. Interestingly, some genes in *Acomys* associated with protection and repair already had elevated expression in control animals relative to *Mus* (Fig. S2E). Taken together, these data suggest that in response to retinal injury, both *Acomys* and *Mus* initiate MG signaling for cell stress, death and wound healing. However, in *Acomys* MGs, there appears to be less signaling for inflammation and more activation of gene expression programs related to development, cell migration, and tissue morphogenesis.

### *Acomys* respond to inner retinal damage with a proliferative immune response and limited reactive gliosis

Microglia are the primary immune cell in the retina; normally, microglia monitor the environment and are concentrated around synaptic layers, displaying a ramified morphology indicative of tissue surveillance (Silverman and Wong 2018). Following retinal injury in mice, activated microglia accumulate in the damaged area and phagocytose dead or dying cells; this is typically accompanied by cell proliferation in a fraction of immune cells (Wohl, Schmeer et al. 2010). To compare the innate immune response following retinal damage in *Acomys* and *Mus*, we quantified the density of IBA1+ immune cells after injury. IBA1 is a broad immune cell marker, labeling all microglia subpopulations, as well as infiltrating monocytes and macrophages (Shapiro, Perez et al. 2009). In uninjured retinas, IBA1+ cells appeared similarly distributed in both species (Fig. S3A). Quantification of IBA1+ cells after NMDA damage revealed an increase in density across the timepoints in treated animals of both species, with the peak of microglia density at around 4 dpi in *Mus* and around 8 dpi in *Acomys* (Fig. 7A-B; three-way ANOVA, significant main effects: species (F=82.79, P<0.0001), treatment (F= 178.58, P<0.0001), time (F=7.54, P<0.001), significant interactions: species x time (F=3.16, P=0.02), species x treatment (F=120.07, P<0.0001), treatment x time (F=11.43, P<0.0001) and species x time x treatment (F=11.852, P<0.0001). Interestingly, the density of IBA1+ cells was consistently higher in *Acomys* compared to *Mus* across all timepoints (Fig. 7A-B); *Acomys* IBA1 protein levels were also elevated after retinal injury compared to *Mus* as detected by western blot (Fig. S3B-C; three-way ANOVA, significant main effects: species (F=50.13, P<0.001) and time (F=3.70, P=0.005)).

**Figure 7:**
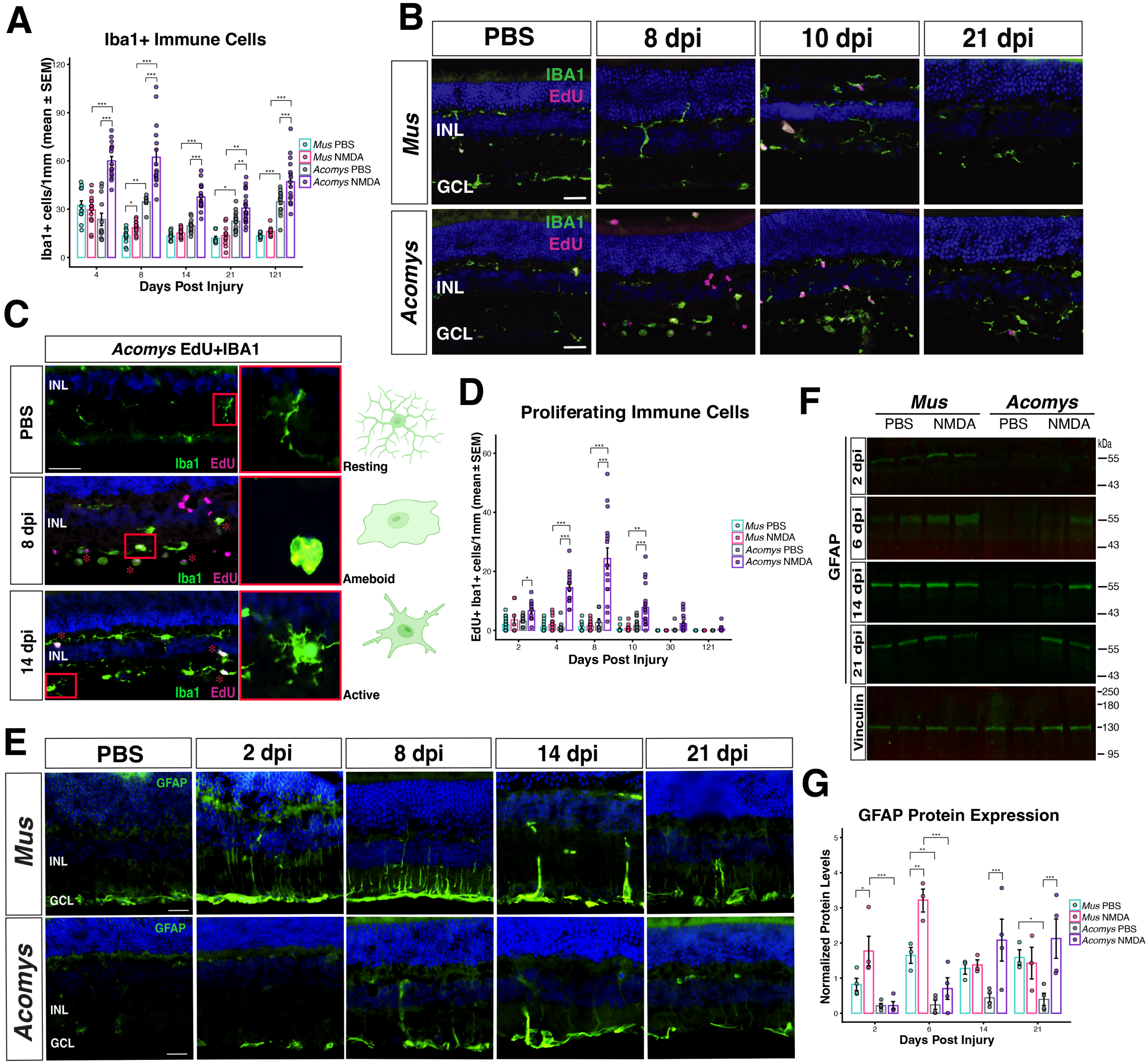
Following retinal damage, *Acomys* mount a robust and proliferative immune response without reactive gliosis. (A) Quantification of IBA1+ immune cells in PBS injected versus NMDA injected retinas of *Acomys* and *Mus* 4-121 dpi (three-way ANOVA, significant main effects: species, F=82.79, P<0.0001, treatment, F= 178.58, P<0.0001, time, F=7.54, P<0.001, significant interactions: species x time, F=3.16, P=0.02, species x treatment, F=120.07, P<0.0001, treatment x time, F=11.43, P<0.0001, and species x time x treatment, F=11.852, P<0.0001). n=3-4 for *Mus* and n=4-7 for *Acomys*. (B) Representative images of IBA1+ (green) cells co-labeled with EdU (purple) of PBS versus NMDA injected retinas in *Acomys* and *Mus*. (C) Representative images of IBA1+ immune cells (green) co-labeled with EdU (purple) in PBS injected and NMDA injected *Acomys* retinas. Inset shows enlarged images of microglia in various activation states (red squares) and schematic representations of those activation states. (D) Quantification of EdU+IBA1+ cells of PBS injected versus NMDA injected retinas in *Acomys* and *Mus* (three-way ANOVA, significant main effects: species, F=26.74, P<0.0001, treatment, F= 68.38, P<0.0001, time, F=6.649, P<0.001, significant interactions: species x time, F=4.77, P=0.002, species x treatment, F=61.43, P<0.0001, treatment x time, F=11.22, P<0.000, and species x time x treatment, F=8.94, P<0.0001). n=3-4 for *Mus* and n=5-7 for *Acomys*. (E) Representative images of GFAP (green) immunolabeled retinal sections from of PBS versus NMDA injected *Acomys* and *Mus* 2-21 dpi. (F) Western blot of GFAP protein levels in PBS injected versus NMDA injected retinas of *Acomys* and *Mus* 2-21 dpi and control blot for Vinculin. (G) Quantification of GFAP protein levels in PBS versus NMDA injected retinas of both species normalized to Vinculin loading control (three-way ANOVA, significant main effects: species, F=25.93, P<0.0001, treatment, F=26.54, P<0.0001, time, F=4.19, P=0.01, significant interactions: species x time, F=7.14, P<0.001, and species x treatment x time, F=6.18, P=0.001). n=3-4 for all. Abbreviations are as follows: INL, inner nuclear layer; GCL, ganglion cell layer. Scale bar = 50 μm. p < 0.001***, p < 0.01**, p < 0.05*.

Microglia exist in different functional states depending on the tissue environment and stimulus. These functional states correlate with different morphologies (Giulian 1987, Ramirez, de Hoz et al. 2017, Vidal-Itriago, Radford et al. 2022): ramified microglia have long processes and are associated with homeostasis and tissue surveillance. Activated microglia are more globular, have retracted their processes to varying degrees, and are associated with an active immune response including phagocytosis, inflammation and proliferation. While many *Mus* microglia displayed an activated morphology, especially in the early timepoints after injury, activated microglia persisted in the retinas of *Acomys* through 21 dpi while *Mus* microglia returned to a ramified state by 14 dpi (Fig. 7B-C). Additionally, in *Acomys,* a large portion of these activated microglia co-labeled with EdU, indicating they were proliferating (Fig. 7C-D). While there was also a population of proliferating microglia in *Mus* after injury, there were significantly more proliferating microglia in *Acomys,* with a peak density at 8 dpi (Fig. 7D; three-way ANOVA, significant main effects: species (F=26.74, P<0.0001), treatment (F= 68.38, P<0.0001), time (F=6.649, P<0.001), significant interactions: species x time (F=4.77, P=0.002), species x treatment (61.43, P<0.0001), treatment x time (F=11.22, P<0.0001) and species x time x treatment (F=8.94, P<0.0001)).

Following retinal injury in mammals, activated microglia release inflammatory factors that drive MG into a state of reactive gliosis. In this state, they upregulate and accumulate intermediate filament proteins, such as glial fibrillary acidic protein (GFAP) (Friedlander 2007, Yi, Liu et al. 2023). This results in the formation of a gliotic scar, which is thought to inhibit regeneration. In contrast, after retinal damage in the zebrafish the microglia are activated and there is a brief inflammatory response, but low expression of GFAP results in a permissive environment for regeneration (Lenkowski and Raymond 2014). Accordingly, we compared the level of GFAP expression after retinal injury between *Mus* and *Acomys* by IHC and western blot. Following NMDA injection, *Mus* retinas expressed high levels of GFAP by 2 dpi, whereas there was little GFAP expression in *Acomys* during that time (Fig. 7E-G, Fig. S3D-E). Quantification of GFAP protein showed significant differences between the species and confirmed the delay of GFAP expression in *Acomys* (Fig. 7D-E; Fig. S3D; three-way ANOVA, significant main effects: species (F=25.93, P<0.0001), treatment (F=26.54, P<0.0001), time (F=4.19, P=0.01), significant interactions: species x time (F=7.14, P<0.001), and species x treatment x time (F=6.18, P=0.001)). Interestingly, starting around 6 dpi there was some upregulation of GFAP in *Acomys*, which continued to increase through 14 dpi; however, GFAP levels never reached the peak levels observed in *Mus* retinas following injury. Taken together, these results indicate that *Acomys* mounts a robust immune response after retinal injury that features a significant increase in activated, proliferating microglia, but which lacks the GFAP-associated reactive gliosis observed in *Mus*.

### Transcriptomic changes confirm microglial activation and proliferation in addition to low inflammation and minimal fibrosis in *Acomys* after retinal damage

To examine the transcriptomic response of the microglia and subsequent MG reaction, we probed our snRNA-Seq dataset for gene expression signatures associated with microglial activity. We also interrogated the published *Mus* dataset to compare expression patterns of immune and fibrosis regulating markers after NMDA retinal damage. Microglia were isolated and clustered from both datasets using expression of characterized marker genes (Fig. 8A-B). UMAP of the microglial activation marker *Trem2* identified clusters of activated microglia in both *Acomys* and *Mus* in response to NMDA damage (Fig. 8C; (Jana, Palencia et al. 2008, Hammond, Dufort et al. 2019, Liu, Shi et al. 2022). We detected increased average expression of cell proliferation genes *Ccnd1, Cdk4, Ki67* and *Mcm2/4* in microglial clusters in both *Acomys* and *Mus* (Fig. 8D). Genes associated with cell proliferation immediately increased in *Mus* retinas after injury whereas in *Acomys* there was a slight delay to 1 dpi (Fig. 8D). GO term analysis for DEGs revealed different injury responses in the microglial subpopulations. In *Acomys*, the top two enriched pathways related to development and neurogenesis, whereas in *Mus*, the main signaling pathways involved cell stress and cell death (Fig. S3F-G).

**Figure 8:**
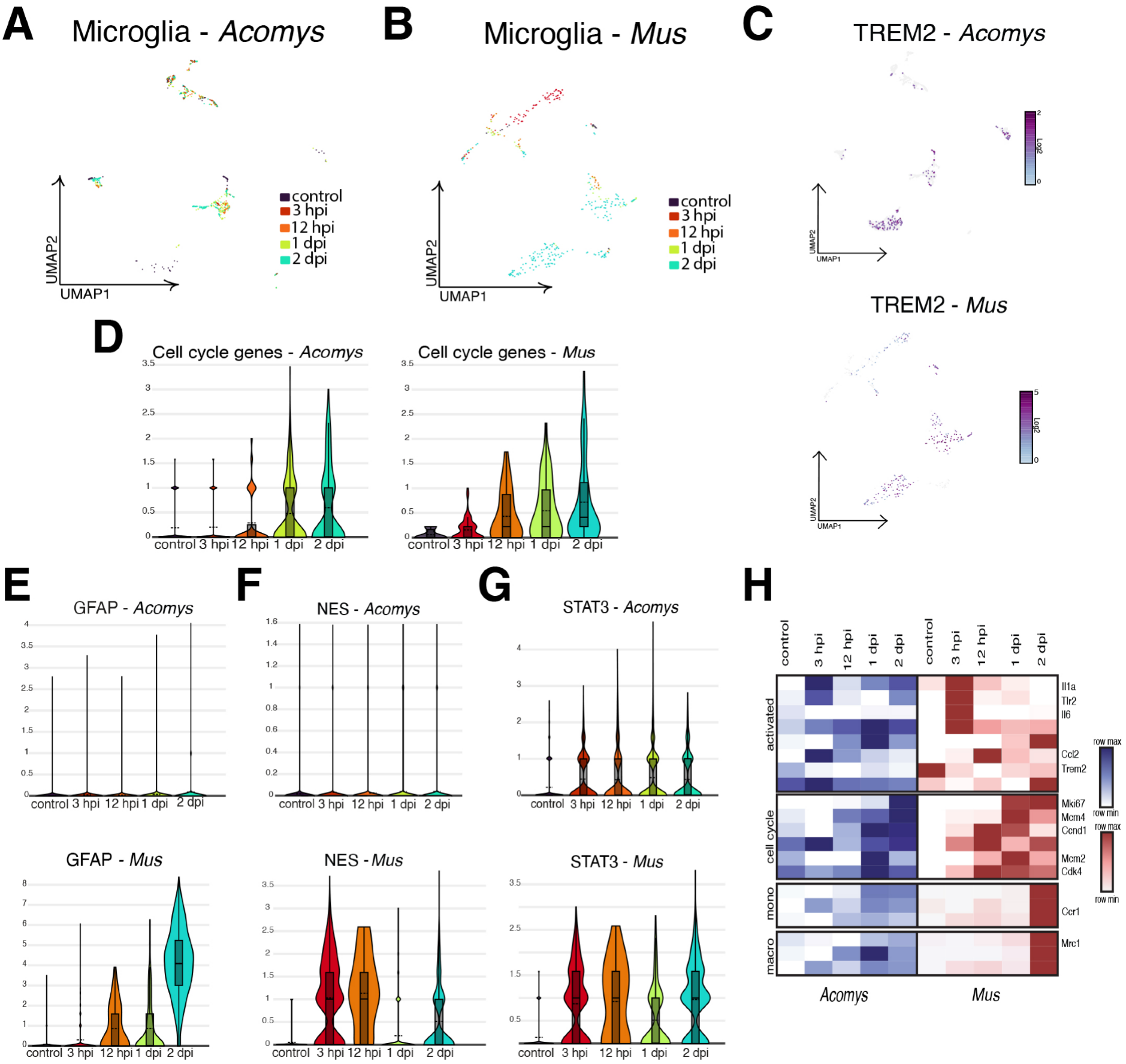
Transcriptomic changes indicate microglial activation, proliferation and low inflammation and fibrosis. SnRNA-Seq UMAP plot of microglia cells labeled by time in both *Acomys* (A) and *Mus* (B) retinas. (C) Activated microglia identified by *TREM2* UMAP expression projection. (D) Violin plot showing average expression of proliferation genes across time in *Acomys* and *Mus*. (E) Violin plots of both species comparing GFAP expression patterns over time. (F) Violin plots of *Acomys* and *Mus* showing Nes expression over time. (G) Violin plots of STAT3 expression patterns over time in *Acomys* and *Mus*. (H) Heatmap expression map of genes associated with microglia activation, proliferation, monocytes, and macrophages in *Acomys* and *Mus*.

After retinal damage both MG and microglia communicate with each other to coordinate the damage response and alter gene expression at the injury site (Harada, Harada et al. 2002, Wang and Wong 2014). To this end, we grouped all glial cells in both datasets based on marker gene expression and assessed expression levels of gliotic and inflammatory genes. Supporting our IHC results, violin plots revealed a striking lack of *Gfap* mRNA expression in retinal glia after injury in *Acomys,* whereas in *Mus* there was a notable increase in *Gfap* expression by 2 dpi (Fig. 8E). *Nestin* (*NES*) is another intermediate filament protein that has a dual role in retinal injury and has been associated with both reactive gliosis and scar formation but is also a marker of glial dedifferentiation in regenerating species (Moon, Cho et al. 2017, Motoyoshi, Saitoh et al. 2023). In *Acomys*, *NES* expression was minimal at early timepoints after injury in the glial cell populations, while there was an immediate increase of *NES* expression in *Mus* (Fig. 8F). Strong expression of inflammatory genes can contribute to inhibition of regeneration and promote glial scarring. The inflammation marker STAT3 has a complex role in repair and regeneration. In zebrafish, STAT3 is immediately upregulated, but this increased expression is transient (Nelson, Gorsuch et al. 2012). In mouse, STAT3 is expressed at high levels after injury and upregulation is sustained; inhibition of STAT3 after retinal damage in mouse increases regenerative potential (Marrero, He et al. 2019, Jorstad, Wilken et al. 2020). In *Acomys* glial clusters, *Stat3* expression was upregulated immediately after injury, then leveled off through 2 dpi, whereas high expression in *Mus* was sustained (Fig. 8G). Heatmap visualization of gene expression shows delayed or attenuated expression in *Acomys* of genes associated with glial activation, such as *Trl2* and *Il6* and cell cycle progression, like *Ccnd1* and *Cdk4* (Fig. 8H). Furthermore, in *Acomys*, some genes associated with monocytes and macrophages, such as *Ccr1* and *Mrc1*, were muted in their upregulation compared to the striking increase observed in *Mus* by 2 dpi, suggesting a smaller population of infiltrating immune cells after injury in *Acomys* than in *Mus* (Fig. 8H). Taken together, the very low levels of GFAP expression and other gliotic markers after injury, along with low expression of genes promoting sustained inflammation, suggests that retinal injury does not induce an acute fibrotic response in *Acomys,* supporting a conducive environment for scar free repair and neural recovery.

## Discussion

Studies on laboratory rodents have concluded that adult mammals possess little to no capacity for CNS regeneration. However, recent studies using spiny mice (*Acomys*) have demonstrated that these animals do possess an enhanced capacity for neural regeneration in the spinal cord (Streeter, Sunshine et al. 2020, Nogueira-Rodrigues, Leite et al. 2022). Our study extends these findings to the retina, where we demonstrate that *Acomys* can recover a population of RGCs after NMDA-induced loss.

In both *Acomys* and *Mus* NMDA damage induces high numbers of apoptotic cells that express apoptotic and cell death markers, followed by a rapid loss of RGCs. Surprisingly, *Acomys* do not exhibit the significant loss of amacrine cells observed in *Mus*. This may result from species-specific differences in NMDA-receptor expression, or from neuroprotective mechanisms present in *Acomys*. *Acomys* could employ other pathways such as anastasis, which could permit the amacrine cells to bypass death even after apoptotic signals are executed (Mohammed, Khosravi et al. 2022). However, given that we observed a significant loss of Hoescht+ nuclei in the GCL after injury, the RGCs are likely equally sensitive to NMDA in *Acomys* as they are in *Mus*.

In *Acomys*, a subset of the proliferative cells detected after NMDA damage were MG, suggesting the possibility that *Acomys* MG can mediate a pro-regenerative response to retinal injury. However, the significant increase in *Acomys* RGC density at 121 dpi after NMDA damage was greater than the number of EdU-positive MG we detected, raising the question of whether MG proliferation alone can account for the RGC recovery we observed. We note that very few EdU+ cells were observed in the control *Acomys* retina, indicating that *Acomys* do not possess a population of resident stem cells like those found in the zebrafish (Wan, Almeida et al. 2016). This lack of an already cycling population of MG could account for the more limited proliferative response in *Acomys* relative to robust regenerators like zebrafish. However, it is also possible that our experimental methods did not capture the entirety of MG proliferation during the early phases after injury; there may also be a further wave of proliferation after 10 dpi (our last EdU injection). An alternative approach of adding EdU to the drinking water for the duration of the experimental period could be explored to address this question.

The precise role that immune cells play in retinal injury response is still unclear and likely species-specific. In zebrafish, studies suggest that microglia promote cell proliferation after damage, although more recent work suggests microglia are dispensable for retinal regeneration (Mitchell, Lovel et al. 2018, Conedera, Pousa et al. 2019, Song, Parsana et al. 2024). In mouse, microglia are thought to promote inflammation and inhibit MG proliferation; depletion of microglia enhances retinal regenerative potential after injury (Todd, Finkbeiner et al. 2020). *Acomys* had higher numbers of IBA1+ cells in both control and injured retinas compared to *Mus*, suggesting that *Acomys* have more microglia at baseline, or a small proliferative response to PBS injection in the control retinas. However, *Acomys* did not have a strong infiltration of macrophages or monocytes after injury compared to *Mus*. It was reported that *Acomys* respond to ear pinna injury with less of the classical pro-inflammation macrophages and more pro-repair macrophages at the injury site, which release cytokines that promote complex tissue regeneration (Brant, Yoon et al. 2016, Simkin, Aloysius et al. 2024). It has also recently been reported that monocyte-derived cells recruited to the injury site restrict MG differentiation in the mouse retina (Blasdel, Bhattacharya et al. 2024). Currently, it is unclear whether *Acomys* microglia or monocytes are beneficial or detrimental with respect to retinal repair. Future studies will address this question by assessing the retinal damage response after experimental immune cell depletion.

One major barrier to retinal regeneration in mammals is sustained inflammation, resulting in fibrotic scarring, preventing injured axons from reconnecting to their targets (Moeendarbary, Weber et al. 2017). *Acomys* can functionally repair their spinal cord after injury, which is associated with fewer GFAP+ glial cells and a lack of glial scarring (Streeter, Sunshine et al. 2020, Nogueira-Rodrigues, Leite et al. 2022). Similarly, we found that GFAP and NES were not upregulated in the *Acomys* retina in the first 2 days after retinal injury, whereas they were strongly upregulated following injury in *Mus.* Our IHC data also support a lack of strong GFAP upregulation in *Acomys* after injury. Interestingly, some GFAP expression was observed in *Acomys* around 6 dpi, which persisted through 21 dpi. This timing of GFAP induction coincides with the peak of MG cell proliferation in *Acomys*. Previous studies have associated GFAP expression with MG proliferation in regenerating species (Vazquez-Chona, Swan et al. 2011). This suggests that GFAP isn’t inherently inhibitory to retinal regeneration, and its expression at later timepoints after injury may promote MG proliferation depending on the context. Additionally, expression patterns of inflammatory markers in *Acomys* were not only muted compared to *Mus,* but the timing of expression was also delayed. This could also contribute to the lack of acute fibrosis in *Acomys* and underscores that it is not just gene expression levels, but also timing, that are major factors in tipping the balance towards neuronal repair.

Ultimately, we found that *Acomys* can recover a significant portion of RGCs after a NMDA-induced loss, which was clearly detectable via immunolabeling for RBPMS. The snRNA-Seq data also showed a clear loss of a population of RBPMS+ RGCs that recovered by 21 dpi. How does this happen? We observed that after NMDA damage, MG become reactive, exit quiescence, and some MG upregulate ASCL1. Our snRNA-Seq analysis also identified MG gene expression patterns related to wound healing, development, and morphogenesis, with minimal inflammation or fibrotic signaling. Additionally, we observed a small wave of MG proliferation, and we detected a few EdU+ RGCs at 21 and 56 dpi. These results might indicate that *Acomys* MG harbor some pro-regenerative potential. However, NMDA damage did not induce expression of Atoh1/7 (an important regulator of zebrafish RGC regeneration) in the *Acomys* retina (Lust, Sinn et al. 2016, Todd, Hooper et al. 2021), at least not at the timepoints used in our study. The small number of EdU+ RGCs, coupled with the lack of Atoh1/7 expression after NMDA damage, suggests there may be other mechanisms for the RGC recovery we observe, such as direct glia-to-neuron transdifferentiation or unexpected high levels of cellular resilience, which would be an interesting avenue to explore.

There were some limitations to our study. We did not assess visual function or behavior immediately following NMDA damage or at later timepoints when there is significant RGC recovery. Robust visual behavior and function tests have not yet been established for *Acomys*. Due to this, we cannot correlate the loss of RGCs after NMDA injury with functional impairment, nor can we conclude whether the recovered RGCs regain physiological function after damage. Behavioral and functional tests in this model will be an important next step to better understand the physiological relevance of the *Acomys* retinal damage response.

Another limitation of our study is the variability in the *Acomys* retinal injury response across animals. This could be due to several factors. One possible explanation is metabolic differences between animals. *Acomys* have been investigated for decades for their propensity to develop diabetes (Giulian 1987), and a high glycemic index has been linked to poor healing (Katsuhiro, Hui Teoh et al. 2018, Xiang, Wang et al. 2019, Titialii-Torres and Morris 2022). Additionally, there is evidence that hormone levels affect wound closure and can alter macrophage infiltration (Gilliver, Ruckshanthi et al. 2008). *Acomys* are a rare menstruating rodent; therefore, variation in hormone levels depending on estrous cycle stage could impact the regeneration and repair response (Ratnayake, Quinn et al. 2014, Bellofiore, Ellery et al. 2017). Sex differences were also not assessed in this study due to limitations of animal availability. Future studies will aim to parse out the specifics of the inter-individual and sex specific variation in the retinal damage response.

In summary, our study reveals that *Acomys* can naturally mount a unique, pro-reparative response to retinal damage. This response includes proliferation of microglia and MG, resistance to reactive gliosis and inflammatory signaling, and upregulation of neurogenic factors such as ASCL1. This is associated with a recovery of RGCs at 121 dpi (Fig. 9). Our results suggest that a subset of *Acomys* MG have more plasticity and potential for neural repair than was previously assumed to exist naturally in mammals, and that the *Acomys* retina maintains a permissive environment for glial proliferation, and scar free healing. Therefore, studies of *Acomys* provide an opportunity to learn more about the pathways available for retinal regeneration in mammals and suggest there might be different routes to the recovery of damaged retinal neurons, depending on the species. Continuing to explore these differences could offer insight into the potential for human neural regeneration. As such, *Acomys* present a promising model system in which to expand our knowledge about the capacity for retinal repair in mammals.

**Figure 9:**
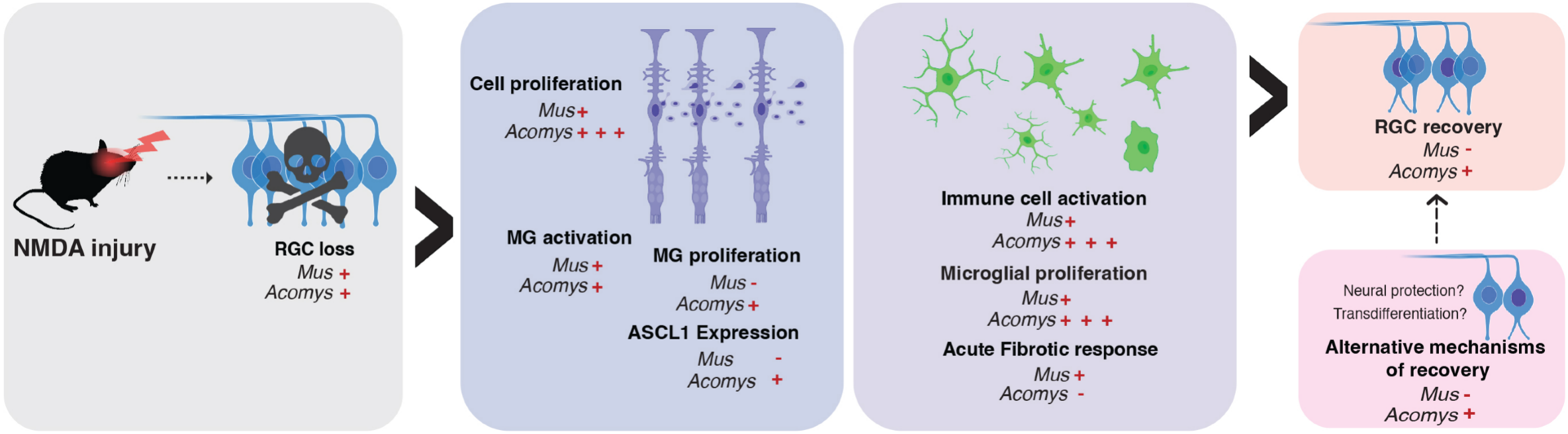
*Acomys* mount a unique, pro-repair response to inner retinal damage. Schematic representation of proposed mechanisms employed by *Acomys* in response to acute retina damage. Illustration constructed using BioRender software, 2026.

## Acknowledgments

We thank members of the Morris lab for their valuable contributions and technical assistance. We also thank Josh Sarli and other members of the Seifert lab for their feedback and animal husbandry expertise. In addition, we thank Amy Ngo, Noah Jones, Ben Heckman, and Mukhtar Mamoori for their exceptional efforts advancing this work.

## Funding

This work was supported through funding from the Retina Research Foundation (to A.C.M. and A.W.S.), and by a National Science Foundation Graduate Research Fellowship (to J.D.B.). Additional support for this study was provided by NIH award R01AR070313 grant to A.W.S. and R01EY036173 to S.B.

## Notes

https://github.com/jiewwwang/Single-cell-retinal-regeneration

http://bioinfo.wilmer.jhu.edu/jiewang/scRNAseq/Count_matrix/

### Competing Interest Statement

The authors have declared no competing interest.

