## Supplemental data for "Spiny mice are resistant to retinal fibrosis and display a capacity for ganglion cell recovery after NMDA-induced injury"

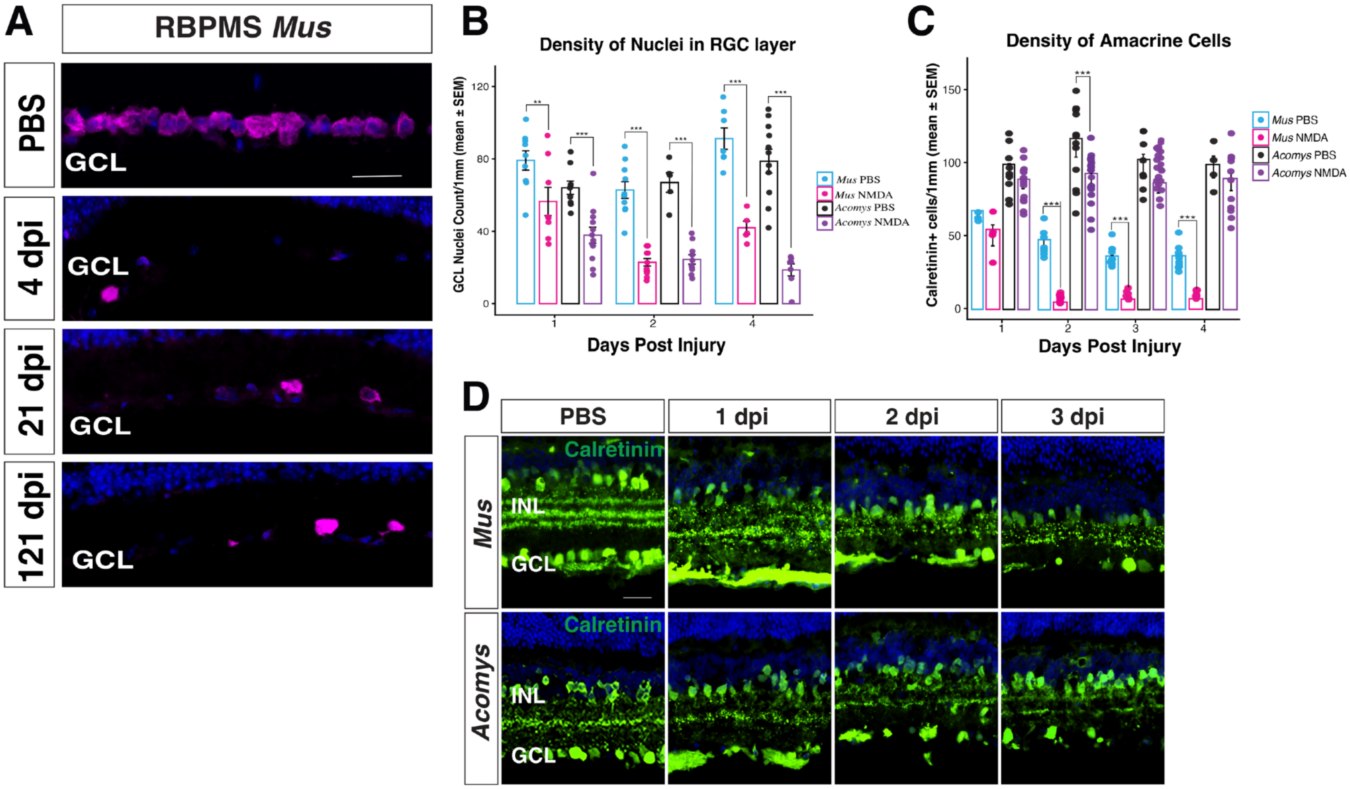


**Supplementary Figure 1: Inner retina cell loss in response to acute retinal damage in *Acomys* and *Mus*.**

(A) Representative images of retinal sections immunolabeled for the RGC marker RBPMS from PBS versus NMDA injected retinas of *Acomys* and *Mus*. (B) Quantification of cell nuclei in PBS versus NMDA injected retinas of *Acomys* and *Mus* at 1-4 dpi. n=3-5. (C) Quantification of Calretinin+ amacrine cells (three-way ANOVA, significant main effects: species, $F=103.77$, $P<0.0001$, treatment, $F= 77.14$, $P<0.0001$, significant interactions: species x time, $F=4.10$, $P=0.02$, species x treatment, $F=11.07$, $P<0.0001$, treatment x time, $F=3.95$, $P=0.009$). n=3-4 for *Mus* and n=4-6 in *Acomys*. (D) Representative images of Calretinin+ (green) immunolabeled amacrine cells in PBS versus NMDA injected retinal sections from both species. Scale bar, 50 μm for panel A; 20 μm for panel D. Abbreviations are as follows: INL, inner nuclear layer; GCL, ganglion cell layer. $p < 0.001$***, $p < 0.01$**, $p < 0.05$*.

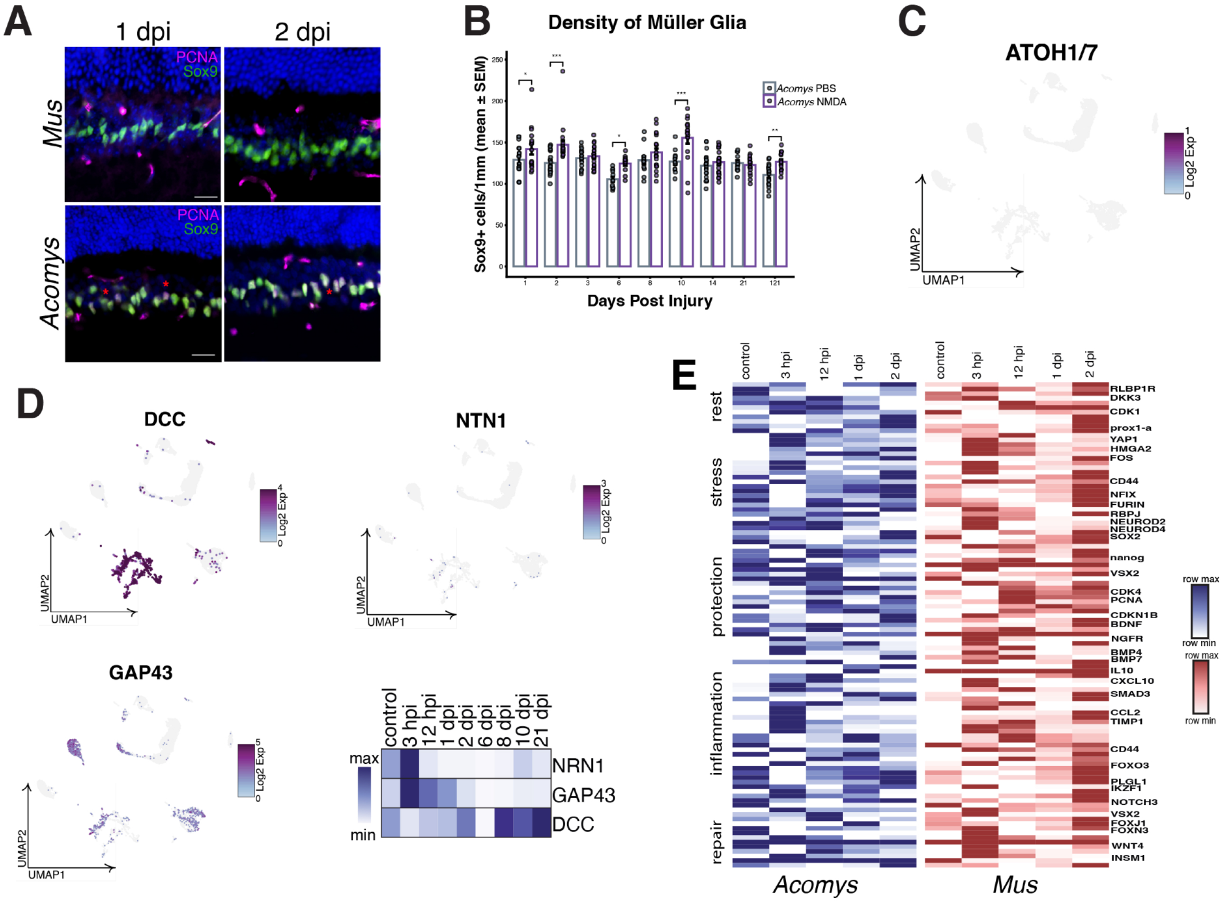



**Supplementary Figure 2: *Acomys* MG injury response**

(A) Representative images of retinal sections immunolabeled for PCNA and Sox9 from PBS versus NMDA injected retinas of *Acomys* and *Mus*. (B) Quantification of SOX9+ cells from PBS injected and NMDA injected retinas in *Acomys* (two-way ANOVA, significant main effects: treatment, $F=12.477$, $P<0.001$, time, $F=3.132$, $P=0.007$, significant interactions: treatment x time, $F=3.042$, $P=0.008$). n=4-7. (C) UMAP plot of *Atoh1/7* expression across MG cell clusters in *Acomys.* (D) UMAP expression graphs and heatmap expression pattern plot of axon development and guidance genes *DCC, NRN1* and *Gap43* in *Acomys* MG cell clusters after injury. (E) Heatmap showing expression patterns in MG of common genes associated stress, protection, inflammation and reparative processes. Scale bar, 50 μm for panel A; 20 μm for panel D. Abbreviations are as follows: INL, inner nuclear layer; GCL, ganglion cell layer. $p < 0.001$***, $p < 0.01$**, $p < 0.05$*.

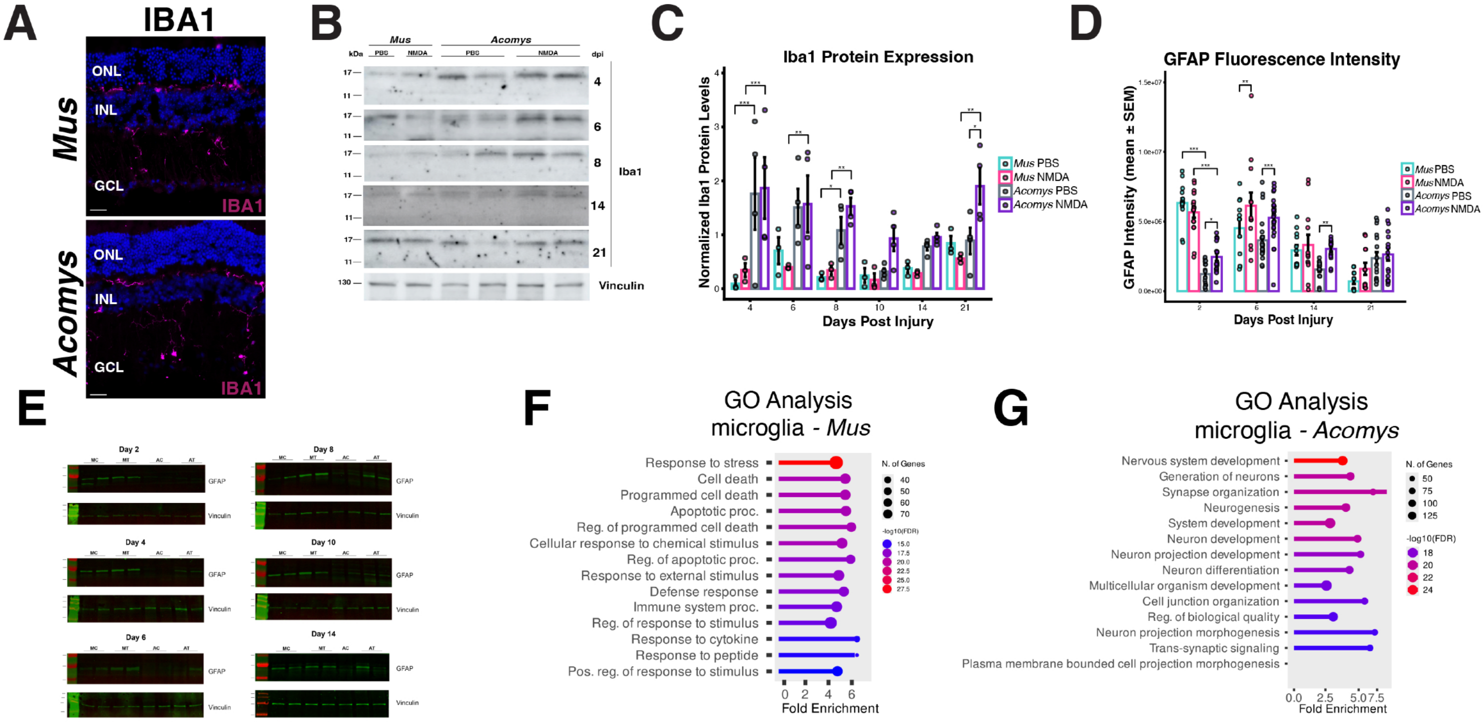


**Supplementary Figure 3: Immune reaction in *Acomys* and *Mus* after retinal damage.**
(A) Representative images of uninjured retinal sections immunolabeled for IBA1 from *Mus* and *Acomys*. (B) Western blot image of IBA1 protein levels in PBS injected versus NMDA injected retinas of *Acomys* and *Mus* 4-21 dpi and control blot of Vinculin. (C) Quantification of IBA1+ protein levels in PBS versus NMDA injected retinas from *Acomys* and *Mus* at 1-21 dpi (three-way ANOVA, significant main effects: species, $F=50.13$, $P<0.001$, and time, $F=3.70$, $P=0.005$). $n=3$-$4$ for *Mus* and $n=4$-$7$ in *Acomys*. (C) (D) Quantified fluorescence intensity of GFAP immunolabeled sections from PBS injected versus NMDA injected retinas from *Acomys* and *Mus* (three-way ANOVA, significant main effects: species, $F=10.05$, $P<0.0001$, treatment, $F=20.73$, $P<0.0001$, time, $F=14.23$, $P<0.0001$, significant interactions: species x time, $F=10.36$, $P<0.001$). $n=3$-$4$ for *Mus* and $n=4$-$6$ for *Acomys*. (E) Western blot image of GFAP protein levels in PBS versus NMDA injected retinas of *Acomys* and *Mus* 2-14 dpi and control blot of Vinculin. $n=3$ for *Mus* and $n=4$ for *Acomys*. $p < 0.001$***, $p < 0.01$**, $p < 0.05$*. (G) GO term biological processes analysis for microglial activity in response to retinal damage in *Mus* (F) *Acomys*. Scale bar, 50 μm for panel A; 20 μm for panel D. Abbreviations are as follows: INL, inner nuclear layer; GCL, ganglion cell layer. $p < 0.001$***, $p < 0.01$**, $p < 0.05$*.
